# OVALAMA: A Recombinant Surrogate Antigen for Analysis of BCR-Dependent Processing and Presentation

**DOI:** 10.64898/2026.12.11.773455

**Authors:** Sohret M. Gokcek, Zhongcheng Zou, John Herrick, Amir Shoja, Tony Nguyen, Meha V. Patel, Clare K. Cimperman, Alec Calanche, Vishal Singh, Anisha Sharma, Peter D. Sun, Susan K. Pierce, Billur Akkaya, Munir Akkaya

**Affiliations:** Division of Rheumatology and Immunology, Department of Internal Medicine, The Ohio State University College of Medicine, Columbus, Ohio, USA; Department of Microbial Infection and Immunity, The Ohio State University College of Medicine, Columbus, Ohio, USA; Pelotonia Institute for Immuno-Oncology, The Ohio State University Comprehensive Cancer Center, Columbus, Ohio, USA; Laboratory of Immunogenetics, National Institute of Allergy and Infectious Diseases, National Institutes of Health, Rockville, Maryland, USA; Department of Neurology, The Ohio State University College of Medicine, Columbus, Ohio, USA

## Abstract

Antigen processing and presentation by B cells shape both B cell fate and antigen-specific T-cell responses in protective immunity and autoimmunity. Investigating these processes in knockout and mutant mice often requires extensive breeding to introduce antigen-specific B cell receptors (BCRs) and, in some systems, compatible MHC alleles, limiting rapid hypothesis testing. Here, we introduce OVALAMA (OVA-Linked Anti-Mouse IgM Antibody), a recombinant fusion protein that couples engagement of endogenous IgM BCRs to delivery of intact ovalbumin. OVALAMA enters intracellular antigen-processing compartments of polyclonal B cells and supports antigen-specific activation and proliferation of OT-II CD4⁺ T cells. The system reproduces the previously established inhibitory effect of TLR9 stimulation on B cell-driven T-cell proliferation. Moreover, brief ex vivo loading of B cells with OVALAMA elicits robust antigen-specific T-cell responses in vivo following adoptive transfer. OVALAMA thus provides a molecularly defined, renewable platform for investigating BCR-dependent antigen processing and presentation across existing genetic models without specialized breeding in BCR transgenic and/or MHC-compatible strains.

## Introduction

Antigen presentation by B cells is a central determinant of their participation in T-cell-dependent immune responses. By displaying antigen-derived peptides on major histocompatibility complex class II (MHC-II) molecules, B cells engage cognate CD4⁺ T cells and obtain signals supporting survival, proliferation, germinal-center participation, and differentiation. The efficiency of this interaction affects competition for T-cell help and selection during antibody affinity maturation^1, 2^. B cell MHC-II-dependent antigen presentation can also promote pathogenic T-cell responses independently of antibody secretion, as demonstrated in experimental autoimmune encephalomyelitis induced by protein autoantigen^3^. Understanding how B cells acquire, process, and present antigen is therefore essential for explaining both the fate of antigen-activated B cells and the immune responses they help direct.

Unlike dendritic cells and macrophages, conventional follicular B cells are relatively inefficient at nonspecific uptake of limiting quantities of protein antigen and instead specialize in selective acquisition through their clonally expressed B cell receptors (BCRs). BCR binding concentrates cognate antigen, promotes receptor-mediated internalization, and delivers protein into compartments supporting proteolysis and MHC-II peptide loading^4^. Foundational experiments by Casten and Pierce demonstrated that receptor targeting can enhance presentation of a native protein to helper T cells by as much as three orders of magnitude compared with the same soluble protein without targeting^5^. Thus, the identity of the uptake receptor, rather than antigen availability alone, is integral to the physiology of B cell presentation.

The BCR is more than an antigen-delivery device. Its engagement triggers signaling that is spatially coordinated with receptor internalization and intracellular routing. Chaturvedi and colleagues showed that endocytosed BCRs continue to regulate MAPK and Akt signaling from intracellular compartments^6^. Earlier work also established that anti-immunoglobulin-mediated signaling can augment the antigen-presenting function of B cells, even separately from physical delivery of an antigen–receptor complex^7^. Our previous studies further underscored this connection between antigen recognition and cell fate. We found that BCR stimulation initiates metabolic remodeling but, without an appropriate second signal, progresses to mitochondrial dysfunction and activation-induced cell death; cognate T-cell help or TLR9 stimulation can rescue the cells^8–10^. We also demonstrated that TLR9 stimulation can promote B cell proliferation and differentiation while reducing BCR-dependent antigen capture, processing, peptide–MHC-II display, and productive interactions with antigen-specific T cells^11^. Consequently, measures of B cell activation, survival, or MHC-II abundance cannot substitute for direct assessment of the complete BCR-to-presentation pathway.

BCR-transgenic and knock-in systems have been indispensable for investigating cognate antigen uptake and presentation, but they impose biological as well as logistical constraints. The high frequency of B cells expressing an imposed antigen specificity narrows repertoire diversity and may alter competition for antigen and T-cell help, affinity-dependent selection, and, depending on the receptor, developmental selection and tolerance^12–14^. Consequently, findings obtained in a strongly clonotype-enriched B cell population may not fully reflect antigen-presentation behavior in a diverse polyclonal repertoire. In the hen egg lysozyme (HEL) model, MD4 B cells capture HEL through a transgenic BCR and present HEL-derived peptides on I-A☐ to 3A9 CD4⁺ T cells. Incorporating a transgenic animal model maintained on the commonly used H-2ᵇ background requires breeding together the MD4 receptor, the transgene, and an H-2☐ haplotype. An additional obstacle is the close genetic linkage of MD4 to H-2 on chromosome 17, with an estimated separation of approximately 1 centimorgan^15^. MD4-positive H-2☐/☐ heterozygotes are consequently much easier to generate than MD4-positive H-2☐/☐ animals. In our own TLR9-deficiency studies, the practical endpoint was also an MD4-positive, H-2☐/☐ genotype, nevertheless still requiring multiple crosses and genotyping steps^11^. Coexpression of I-A☐ and I-A☐ can constrain the abundance of the cognate restriction element and, in our experience, the heterozygous configuration reduced the HEL/3A9 assay signal. Mixed donor MHC haplotypes can additionally complicate adoptive-transfer experiments unless appropriately matched recipients are used. Together, the repertoire constraints, genetic linkage, and breeding requirements limit the suitability of this system for rapid screening of genetic perturbations.

Linking HEL to ovalbumin (OVA), either as an OVA-derived peptide or intact OVA protein, can make the OT-II/I-A☐ readout accessible to MD4 B cells on an H-2ᵇ background, reducing the need to introduce an H-2☐ allele^16, 17^. Nevertheless, this approach still depends on a HEL-specific BCR-transgenic population, retaining the restricted-repertoire context and requiring additional crosses for new genetic alterations. HEL–OVA preparations that conjugate HEL to the OVA₃₂₃–₃₃₉ peptide rather than intact OVA bypass the need for B cells to generate the OT-II epitope from full-length OVA^18^. Although this format may enhance peptide–MHC-II presentation, it limits the assay’s ability to assess processing of intact OVA. These approaches demonstrate the convenience of an OVA-specific, I-A☐-restricted OT-II readout, particularly because H-2ᵇ is the background of many available knockout and genetically modified mouse strains.

Other approaches to interrogating B cell antigen presentation bypass different steps of the physiological pathway. Addition of high concentrations of soluble OVA relies largely on antigen uptake independent of cognate BCR engagement; in our hands, even very high doses have generally produced limited OT-II activation without robust proliferation. Separate anti-IgM stimulation can provide a BCR signal, but does not physically couple that signal to uptake of the supplied protein. Loading B cells directly with OVA peptide is a useful control for peptide–MHC-II display and T-cell responsiveness, but omits intact-protein capture and proteolysis^19^. Delivery through the endocytic receptor DEC205 can enhance peptide–MHC-II display and T-cell help without requiring BCR engagement^20^. Other surface-targeting strategies, including CD19-directed antigen delivery, can be used with polyclonal B cells but follow receptor-specific uptake and signaling pathways distinct from direct BCR capture^21, 22^. Moreover, systemic DEC205 targeting may reach non-B cell antigen-presenting cells, complicating attribution of in vivo effects. These formats answer important questions about downstream presentation or alternative uptake pathways, but do not recreate the integrated BCR signaling, internalization, and processing steps.

Strategies that retain BCR targeting in polyclonal B cells include sequential biotinylated anti-IgM and OVA delivery, preassembled anti-IgM–OVA–streptavidin complexes, chemically conjugated anti-IgM–OVA, and anti-IgM/OVA-coated particles^19, 23–25^. These approaches provide important proof of concept but introduce distinct preparation and interpretation challenges. Sequential labeling requires additional incubations and washes, during which BCR internalization can reduce access to the initial targeting reagent. Sequential biotin/anti-biotin systems require staged B cell coating, washing, and antigen coupling before coculture, making continuous antigen supplementation throughout B–T-cell coculture incompatible with the experimental design^24^. Streptavidin assemblies and beads require control of biotinylation, antigen-to-antibody stoichiometry, ligand density, and crosslinking valency; uncontrolled assembly can generate heterogeneous aggregates or clumped particles that alter cellular uptake and signaling. Particle size, rigidity, and coating geometry can further affect BCR activation. Indeed, high-density anti-IgM presented on beads was associated with mitochondrial dysfunction and reduced B cell viability in our previous work^10^. Covalently coupled soluble anti-IgM–OVA is a useful single-addition reagent that can remain in multiday cocultures, but requires separate conjugation, purification, and quality control, while the number and location of antigen attachments are not genetically specified^23, 26^. Although each approach is valuable for particular questions, these limitations motivate a renewable, molecularly defined reagent that couples BCR engagement to intact-protein delivery with fewer assay-assembly steps. The advantages and limitations of representative experimental strategies are summarized in Table 1.

**Table 1.**
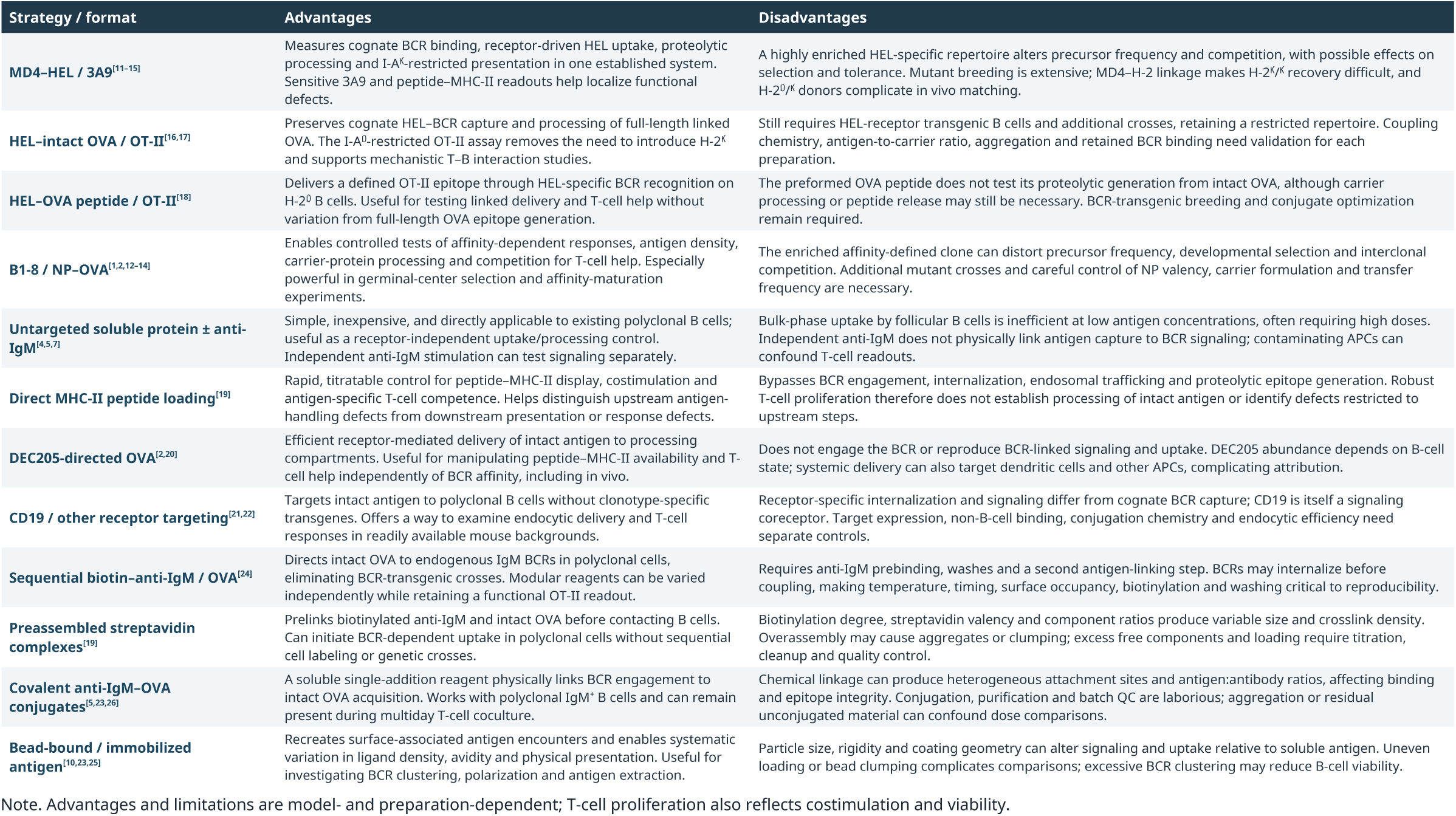
Strategies used to evaluate B-cell antigen processing and MHC-II presentation.

Here, we introduce OVALAMA (**OVA**-**L**inked **A**nti-Mouse Ig**M A**ntibody), a recombinant surrogate antigen constructed from the anti-mouse-IgM Bet-2 clone binding regions, human IgG2σ heavy-chain and human κ light-chain constant regions, and two genetically encoded copies of full-length OVA. Each OVA protein is fused to the C terminus of one antibody heavy chain through an 18-amino-acid flexible linker and followed by a polyhistidine tag. Thus, the assembled molecule couples BCR crosslinking by its two Fab arms to delivery of intact OVA through a single, defined recombinant protein, rather than through separately conjugated antibody and antigen components. Stable Chinese hamster ovary (CHO) cell expression provides a renewable reagent that can be added directly to IgM-expressing polyclonal B cells and maintained during coculture with OT-II CD4⁺ T cells. Because presentation of OVA-derived peptide to OT-II cells is I-A☐ restricted, the system permits direct study of B cells from many existing mutant or transgenic strains already on an H-2ᵇ background without additional breeding onto an antigen-specific BCR or H-2☐ background. This compatibility is particularly useful for pilot studies and preliminary experiments that would otherwise require additional breeding. We evaluate OVALAMA binding, BCR-dependent uptake and intracellular trafficking, antigen-specific T-cell stimulation, its capacity to reveal signaling-associated changes in presentation, and performance in vivo. OVALAMA thereby provides a practical platform for studying the coupled processes of BCR engagement, protein processing, and MHC-II antigen presentation across genetically altered B cell populations.

## Results

### Recombinant OVALAMA retains B cell binding following engineering from the stimulatory Bet-2 clone

Polyclonal anti-IgM preparations are widely used to crosslink the B cell receptor (BCR) and mimic antigen encounter. Their multiple epitope specificities and binding properties can collectively support receptor crosslinking, whereas the stimulatory activity of a monoclonal reagent depends on the epitope specificity, affinity and binding geometry of a single clone. Developing a genetically defined antibody–antigen fusion therefore required selection of a monoclonal anti-IgM antibody with demonstrable B cell-stimulatory activity. Because we could not identify a suitable publicly available antibody sequence at the outset of this project, we prioritized clones with an available hybridoma that could be expanded for antibody sequencing.

We compared 331.12 (ATCC TIB-129)^27^ and Bet-2 (ATCC HB-88)^28^ antibodies with polyclonal anti-IgM in isolated murine splenic follicular B cells. After 24 h, 331.12 did not increase surface expression of CD69 or CD86 relative to unstimulated controls, whereas Bet-2 significantly increased both markers (Fig. 1a,b). Although the response to Bet-2 was smaller than that elicited by polyclonal anti-IgM, its ability to stimulate B cells supported its selection for recombinant engineering. Bet-2 was previously reported to recognize IgM across the mouse strains tested, making it an attractive targeting clone for a reagent intended for use across different genetic backgrounds. We therefore obtained the Bet-2 hybridoma from ATCC, expanded the cells and submitted them for antibody sequencing.

**Figure 1.**
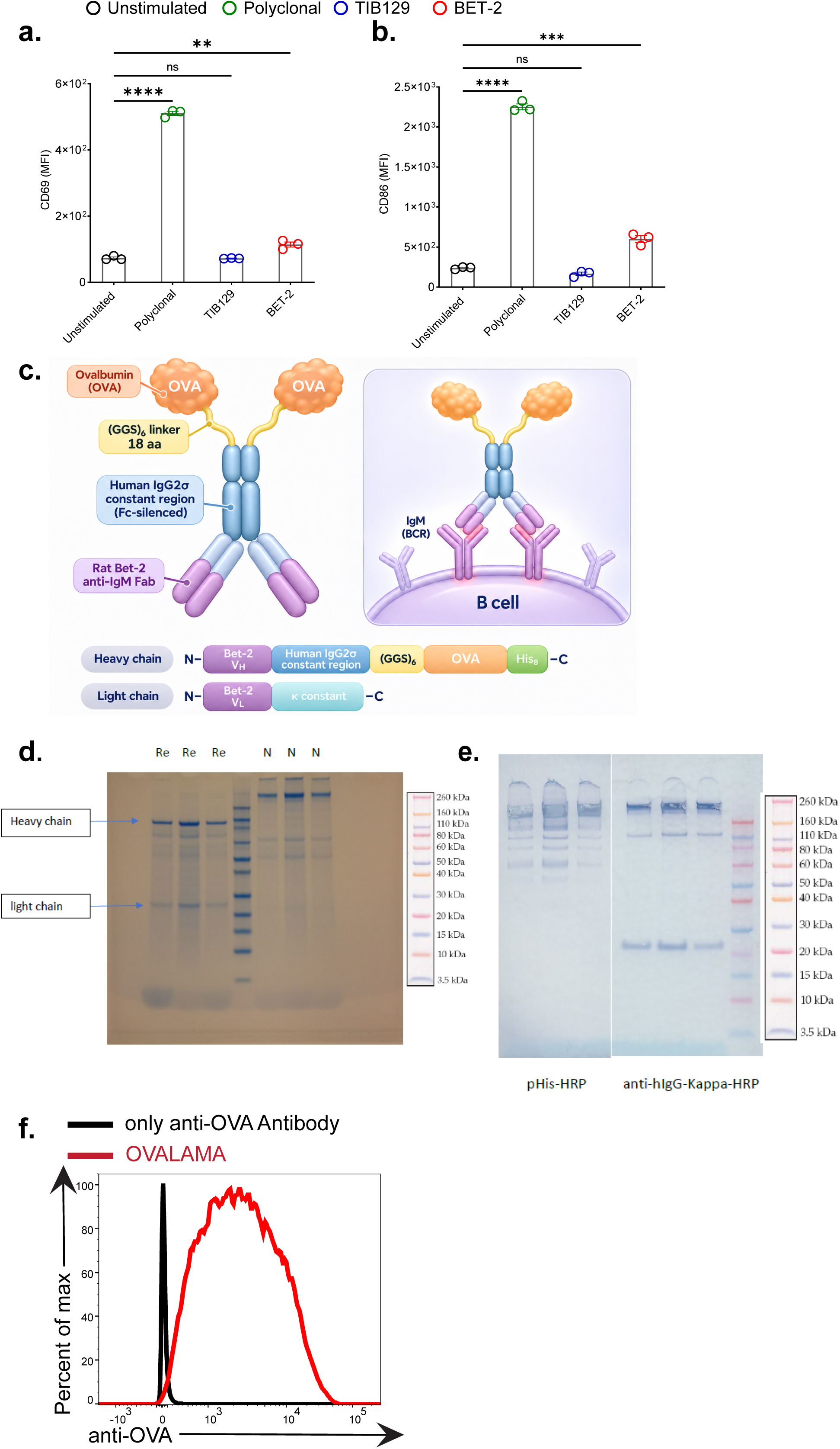
Selection of a stimulatory anti-IgM clone and generation of OVALAMA. a,b) Isolated murine splenic follicular B cells were left unstimulated or cultured for 24 h with 5 µg/mL polyclonal anti-IgM, monoclonal 331.12 (ATCC TIB-129), or monoclonal Bet-2 (ATCC HB-88). Surface expression of CD69 (a) and CD86 (b) was assessed by flow cytometry. Each circle represents an individual replicate; bars and error bars represent the mean and SD, respectively. Statistical significance was determined by one-way ANOVA followed by Tukey’s multiple-comparisons test. Data are representative of two independent experiments, each performed in triplicate. **c)** Molecular architecture of OVALAMA and schematic representation of its engagement of endogenous IgM BCRs. The Bet-2 heavy- and light-chain variable regions are paired with human IgG2σ heavy-chain and human κ light-chain constant regions, respectively. Each heavy chain carries a C-terminal OVA molecule linked through an 18-amino-acid (GGS)₆ linker and followed by an octahistidine (His₈) tag, yielding two IgM-binding Fab arms and two OVA molecules per assembled antibody. The domain organization of the individual heavy and light chains is shown below. Complete nucleotide and amino acid sequences are provided in Supplementary Document 1. **d)** SDS-PAGE of Protein A-purified OVALAMA under reducing (Re) and nonreducing (N) conditions. Arrows indicate the OVA-fused heavy chain and light chain. **e)** Immunoblot detection of OVALAMA using HRP-conjugated anti-polyhistidine (left) and anti-human κ light-chain (right) antibodies. **f)** Representative flow-cytometric assessment of OVALAMA binding to the B cell surface following incubation with OVALAMA-containing CHO-cell culture supernatant for 20 min on ice and subsequent detection using an anti-OVA antibody. Red, OVALAMA-exposed cells; black, antibody control. MFI, mean fluorescence intensity. ns, P > 0.05; **, 0.001 < P ≤ 0.01; ***, 0.0001 < P ≤ 0.001; ****, P ≤ 0.0001.

Using the recovered sequences, we designed OVALAMA by combining the Bet-2 heavy- and light-chain variable regions with human IgG2σ heavy-chain and human κ light-chain constant regions, respectively (Fig. 1c). The Fc-silenced IgG2σ backbone was selected to minimize Fcγ receptor-mediated interactions and complement engagement while retaining a complete IgG scaffold^29, 30^. We retained the Fc-containing format rather than an F(ab′)₂ format to provide a dimeric structural framework for two OVA cargo molecules and to position them away from the antigen-binding arms. Each heavy chain was fused at the C terminus of its Fc region to OVA through an 18-amino-acid glycine–serine linker, (GGS)₆, followed by a C-terminal octahistidine (His₈) tag. This design provides two IgM-binding Fab arms and two OVA cargoes per assembled antibody. The flexible linker supplies spatial separation between the antibody and OVA, while the His₈ tag provides an additional handle for detection and downstream labeling or tracing.

OVALAMA was expressed in stably transfected Chinese hamster ovary (CHO) cells and purified from culture supernatants by Protein A affinity chromatography. Reducing SDS-PAGE resolved bands corresponding to the OVA-fused heavy chain and light chain, whereas nonreducing conditions revealed a prominent higher-molecular-weight species consistent with the assembled antibody–antigen fusion (Fig. 1d). Immunoblotting with anti-polyhistidine and anti-human κ antibodies confirmed the presence of the His-tagged and light-chain components (Fig. 1e). Finally, B cells were incubated with OVALAMA-containing culture supernatant for 20 min on ice, and surface-bound protein was detected using an anti-OVA antibody. OVALAMA-exposed cells showed a clear fluorescence shift relative to the anti-OVA staining control without OVALAMA (Fig. 1f), demonstrating that the secreted fusion protein retained B cell surface binding.

### OVALAMA is internalized and accumulates in intracellular compartments associated with antigen processing and presentation

Having established that recombinant OVALAMA retains its ability to bind the B cell surface, we next investigated whether the fusion protein is internalized and delivered to intracellular compartments involved in antigen processing and presentation. To this end, isolated splenic follicular B cells were cultured in the continuous presence of OVALAMA for 10 min or 1 h, fixed, and examined by confocal microscopy. We assessed the intracellular distribution of OVALAMA in relation to CD71, a marker of early and recycling endosomal compartments; LAMP1, a marker of late endosomal and lysosomal compartments associated with antigen degradation; and H2-M, a key component of the MHC-II peptide-loading machinery.

Confocal microscopy revealed intracellular OVALAMA-associated fluorescence in spatial association with CD71-, H2-M-, and LAMP1-positive compartments (Fig. 2a). Computational visualization of voxels exhibiting above-threshold fluorescence in both the OVALAMA and compartment-marker channels revealed more extensive colocalization following 1 h of incubation than at 10 min, whereas negligible colocalization was detected in control cells. Quantitative analysis of confocal image stacks using Imaris revealed an increase in the proportion of the analyzed ROI volume occupied by colocalized fluorescence for all three compartment markers. This increase was statistically significant for H2-M and LAMP1, with a similar but nonsignificant trend for CD71 (Fig. 2b). These observations demonstrate that internalized OVALAMA reaches compartments associated with antigen degradation and MHC-II peptide loading.

**Figure 2.**
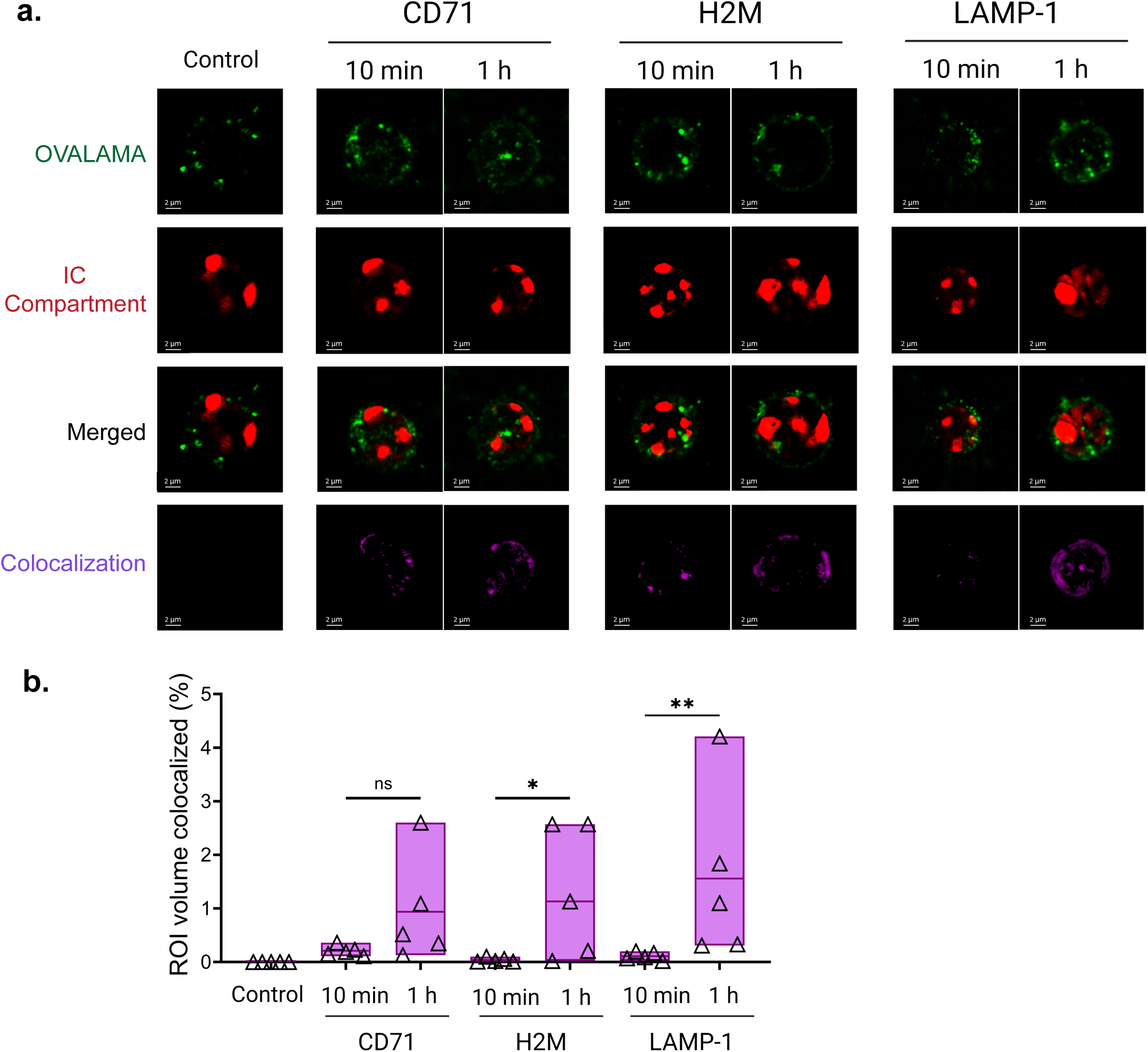
Colocalization of OVA-IgM with intracellular compartment markers in B cells. **(a)** Representative confocal microscopy images of B cells incubated with OVA-IgM for 10 min or 1 h and stained for CD71, H2M, or LAMP-1. OVA-IgM detection is shown in green, intracellular compartment markers in red, and computationally identified colocalized voxels in magenta. Cells incubated in the absence of OVA-IgM but subjected to secondary antibody staining and CD71 staining served as negative controls. Scale bars, 2 µm. **(b)** Quantification of the percentage of the analyzed region of interest (ROI) volume occupied by voxels exhibiting above-threshold fluorescence in both the OVA-IgM and respective compartment-marker channels. Each symbol represents an individual cell (n = 5 per condition). Floating bars indicate the minimum and maximum values, with horizontal lines representing medians. Statistical comparisons between time points were performed using two-tailed Mann-Whitney U tests; **P < 0.01; *P < 0.05; ns, not significant.

To further characterize the intracellular distribution of OVALAMA, we quantified the proportion of compartment-marker fluorescence colocalizing with OVALAMA. This analysis revealed a significant increase in the association of LAMP1-positive compartments with OVALAMA following 1 h of incubation, with a similar but nonsignificant trend for H2-M (Supplementary Fig. S2). No significant temporal difference was detected for CD71. These findings further support the accumulation of OVALAMA in intracellular compartments associated with antigen degradation and MHC-II peptide loading.

Importantly, these experiments were designed to assess antigen uptake and intracellular accumulation under conditions of continuous antigen availability rather than to follow the trafficking kinetics of a synchronized pool of surface-bound antigen. In a conventional pulse–chase experiment, antigen is initially bound to the BCR and unbound antigen is removed before internalization, allowing the temporal redistribution of a defined antigen pool between early and late endocytic compartments to be monitored. In contrast, the continuous presence of OVALAMA in our experimental setup permits ongoing antigen acquisition and delivery to intracellular compartments throughout the incubation period. Accordingly, the increased extent of colocalization at 1 h is consistent with continued antigen uptake and intracellular accumulation of the fusion protein.

Collectively, these findings demonstrate that OVALAMA is internalized by B cells and gains access to intracellular compartments involved in antigen trafficking, proteolytic processing, and MHC-II peptide loading, supporting its suitability as a surrogate antigen for investigating BCR-dependent antigen processing and presentation.

### OVALAMA activates follicular B cells and drives B cell-dependent OT-II T-cell responses

Having established that OVALAMA binds B cells and accumulates in intracellular antigen-processing compartments, we next examined whether the fusion protein retains B cell stimulatory activity and supports functional antigen presentation. Isolated splenic follicular B cells were cultured with increasing concentrations of OVALAMA for 24 h, and surface expression of CD86 and MHC-II was assessed by flow cytometry. OVALAMA induced concentration-dependent increases in both markers (Fig. 3a,c). In comparison with polyclonal anti-IgM F(ab′)₂, OVALAMA elicited a smaller but significant increase in CD86 and MHC-II expression above unstimulated levels (Fig. 3b,d). This response was consistent with the lower stimulatory activity of the parental Bet-2 monoclonal antibody relative to polyclonal anti-IgM observed during clone selection. Thus, incorporation of the Bet-2 antigen-binding regions into the substantially larger, OVA-bearing fusion protein preserved its capacity to stimulate B cells.

**Figure 3.**
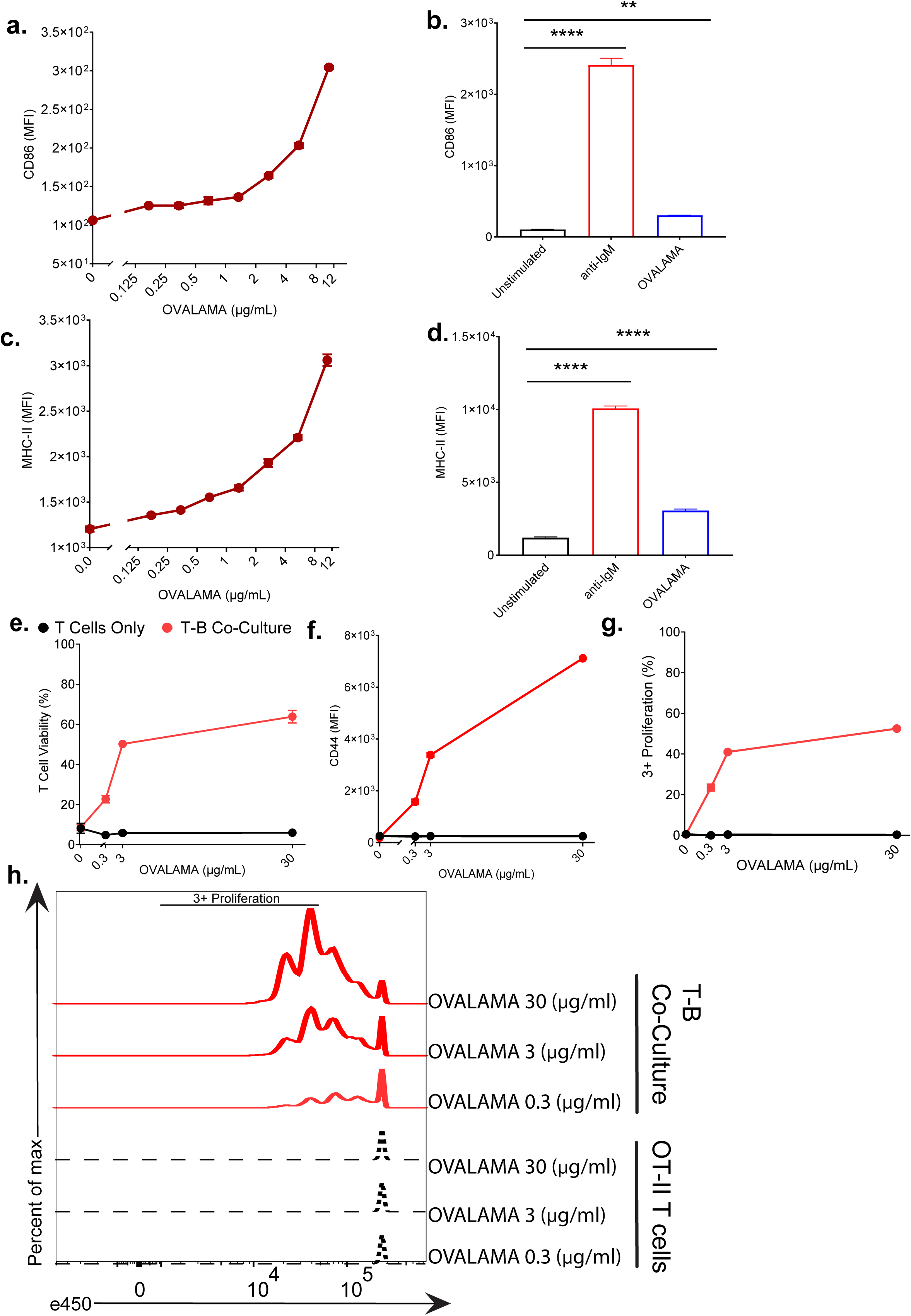
OVALAMA induces B cell activation and dose-dependent OT-II T-cell responses. a-d) Isolated murine splenic follicular B cells were cultured with increasing (a,c) concentrations of OVALAMA for 24 h. Surface expression of CD86 **(a)** and MHC-II **(c)** were assessed by flow cytometry and are presented as mean fluorescence intensity (MFI). **(b,d)** Follicular B cells were left unstimulated or cultured for 24 h with polyclonal anti-IgM F(ab′)₂ (5 µg/mL) or OVALAMA (10.7 µg/mL). Surface expression of CD86 **(b)** and MHC-II **(d)** was assessed by flow cytometry. **(e–h)** Naïve OT-II CD4⁺ T cells were labeled with Cell Proliferation Dye eFluor 450 and cultured alone or together with wild-type follicular B cells for 72 h in the presence of 0, 0.3, 3 or 30 µg/mL OVALAMA. T-cell viability was assessed using a fixable near-infrared viability dye **(e)**, and surface CD44 expression was measured by flow cytometry **(f)**. The percentage of T cells completing at least three divisions was determined from proliferation-dye dilution **(g)**. Representative proliferation-dye dilution profiles of OT-II T cells cultured with or without B cells at the indicated OVALAMA concentrations are shown in **(h)**. Black, T cells cultured alone; red, B cell–T-cell cocultures. MFI, mean fluorescence intensity. **, 0.001 < P ≤ 0.01; ****, P ≤ 0.0001. Representative of three independent experiments each done with duplicates or triplicates.

We next assessed whether OVALAMA-treated B cells could stimulate OVA-specific CD4⁺ T cells (OT-II T cells). Proliferation-dye-labeled naïve OT-II T cells were cultured alone or together with follicular B cells in the presence of increasing concentrations of OVALAMA for 72 h. In B–T-cell cocultures, OVALAMA increased T-cell viability and CD44 expression in a concentration-dependent manner (Fig. 3e,f). These changes were accompanied by an increasing proportion of T cells undergoing at least three divisions (Fig. 3g), as evident from the progressive proliferation-dye dilution (Fig. 3h). In contrast, OT-II T cells cultured without B cells did not show corresponding activation or proliferation, even at the highest OVALAMA concentration tested. These findings demonstrate that OVALAMA supports dose-dependent OT-II responses that require the presence of B cells.

To determine whether exposure to untargeted soluble antigen could reproduce these responses, we cultured B cells and OT-II T cells with soluble OVA at concentrations of up to 100 µg/mL and assessed T-cell responses on days 2, 3 and 4 (Supplementary Fig. S1). This exceeded the maximum OVALAMA concentration of 30 µg/mL by total protein mass and provided a still greater excess on an OVA-equivalent molar basis, accounting for the two OVA molecules carried by each fusion protein. Despite this excess, soluble OVA did not induce detectable T-cell proliferation at any of the time points examined (Supplementary Fig. S1a), although it induced concentration-dependent increases in CD44 expression (Supplementary Fig. S1b,c). Thus, increasing the availability of untargeted soluble antigen was insufficient to reproduce the proliferative response elicited by OVALAMA.

Together, these findings demonstrate that OVALAMA retains B cell stimulatory activity and couples antigen delivery to functional presentation, enabling controlled, dose-dependent activation and proliferation of OT-II T cells.

### OVALAMA detects MHC-II restriction and CpG-mediated inhibition of B cell-driven T-cell responses

We next tested whether OVALAMA could distinguish biologically meaningful differences in B cell antigen presentation. To evaluate MHC-II restriction, we isolated splenic follicular B cells from C57BL/6J mice expressing I-A☐, B10.BR mice expressing I-A☐, and their F1 offspring expressing both alleles. These cells were cocultured with naïve OT-II CD4⁺ T cells, which recognize OVA-derived peptide presented by I-A☐, in the presence of increasing concentrations of OVALAMA. T cells cultured without B cells served as an additional control.

C57BL/6J B cells supported robust, dose-dependent OT-II proliferation, whereas responses in cultures containing B10.BR B cells remained near baseline, as did those of T cells cultured alone (Fig. 4a–d). F1 B cells also supported dose-dependent proliferation, but the proportion of T cells undergoing at least three divisions was lower than in cultures containing C57BL/6J B cells (Fig. 4d). These findings establish that OVALAMA-induced T-cell responses conform to the expected MHC-II restriction and demonstrate that the assay can detect differences in functional antigen presentation associated with the MHC haplotype of the B cell donor.

**Figure 4.**
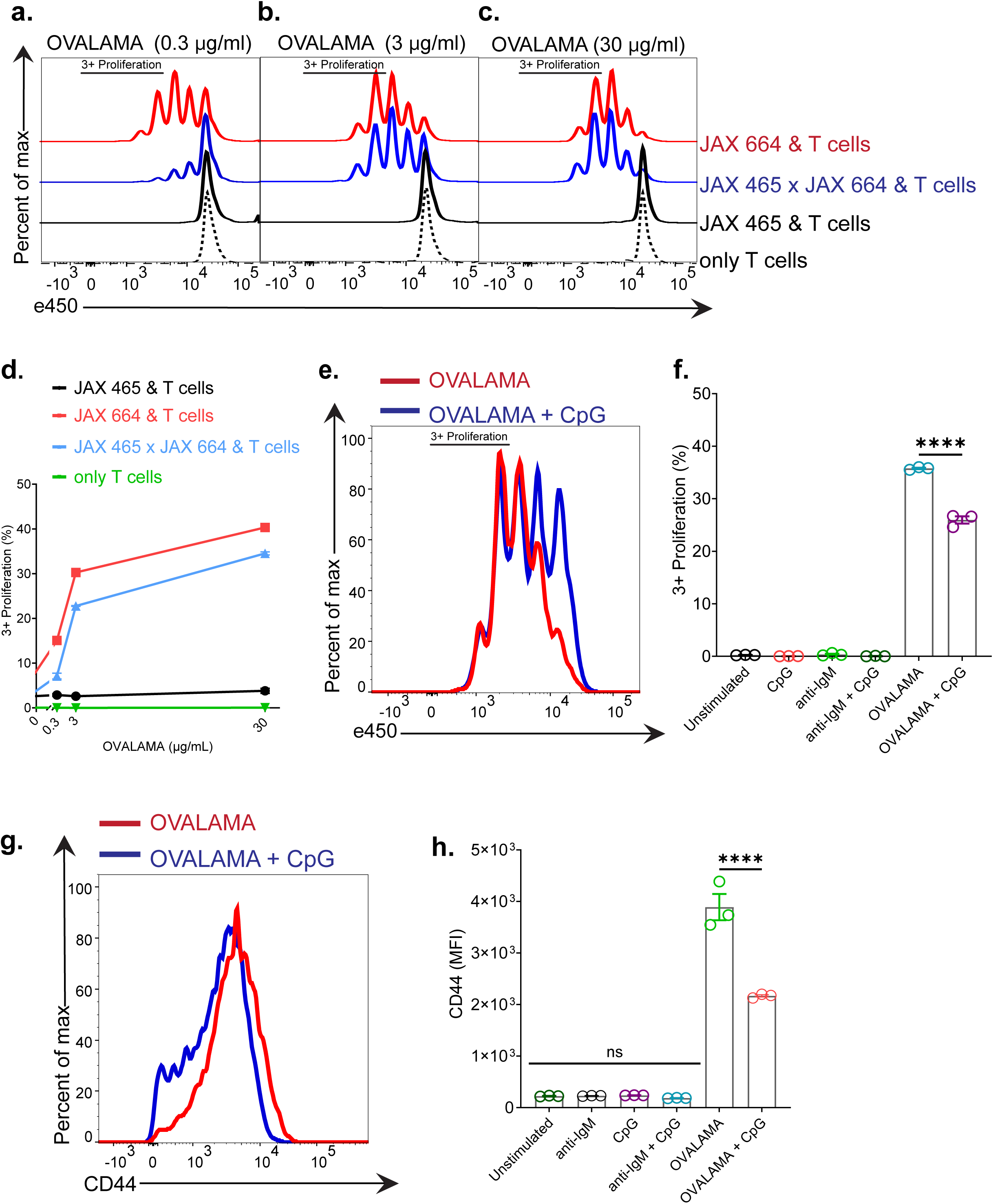
OVALAMA reveals MHC-II-dependent antigen presentation and CpG-mediated suppression of antigen-specific T-cell responses. a–d) Isolated murine splenic follicular B cells from C57BL/6J mice (JAX 000664; H-2☐/☐), B10.BR mice (JAX 000465; H-2☐/☐), or their F1 offspring (H-2☐/☐) were cocultured with eFluor 450-labeled naïve OT-II CD4⁺ T cells for 72 h in the presence of increasing concentrations of OVALAMA. OT-II T cells cultured without B cells served as controls. Representative proliferation-dye dilution profiles at 0.3 **(a)**, 3 **(b)** and 30 µg/mL OVALAMA **(c)** are shown. The percentage of OT-II T cells completing at least three divisions at each OVALAMA concentration is quantified in **(d)**. **e–h)** Follicular B cells were cocultured with eFluor 450-labeled naïve OT-II CD4⁺ T cells for 72 h in the presence of OVALAMA (3 µg/mL), with or without CpG. Additional control cultures received medium alone, CpG alone, or polyclonal anti-IgM (5 µg/mL) with or without 1 µM CpG. Representative proliferation-dye dilution profiles **(e)** and the percentage of T cells completing at least three divisions **(f)** are shown. Surface CD44 expression was assessed by flow cytometry and is presented as representative histograms **(g)** and mean fluorescence intensity (MFI) across the indicated stimulation conditions **(h)**. In (e,g), red and blue traces represent OVALAMA alone and OVALAMA plus CpG, respectively. Each circle in **(f,h)** represents an individual replicate. Data represent two independent experiments. Error bars refer to SD. ns, P > 0.05; ****, P ≤ 0.0001 (One way ANOVA with Tukey test)

We then examined whether OVALAMA could reproduce an established example of signaling-dependent regulation of B cell antigen presentation. We previously demonstrated that CpG-mediated TLR9 signaling impaired the ability of HEL-specific MD4 B cells to process and present antigen and reduced the proliferation and CD44 upregulation of responding 3A9 T cells. Genetic controls established that this inhibitory effect depended on TLR9 expression by B cells rather than T cells^11^. In the OVALAMA system, addition of CpG likewise reduced OT-II proliferation, as shown by proliferation-dye dilution and a significant decrease in the proportion of T cells undergoing at least three divisions (Fig. 4e,f). CpG also significantly reduced CD44 expression in responding OT-II T cells (Fig. 4g,h).

Thus, OVALAMA reproduced the established CpG-mediated inhibition of B cell-driven T-cell responses using polyclonal B cells and OT-II T cells. This biological effect was recovered by direct addition of the fusion protein to a conventional coculture, without generating antigen-specific BCR-transgenic B cell donors or introducing the I-A☐ background required for the HEL–MD4–3A9 system. Together, these experiments demonstrate that OVALAMA preserves the ability to detect biologically informative differences in antigen presentation while substantially simplifying the experimental requirements.

### OVALAMA-loaded B cells drive potent antigen-specific T-cell responses in vivo

We next examined whether OVALAMA could support antigen-specific T-cell responses following adoptive transfer of ex vivo-loaded B cells. Follicular splenic B cells were incubated with OVALAMA at 37 °C for up to 4 h, washed and adoptively transferred. B cells pulsed with an irrelevant moth cytochrome c peptide (pMCC) served as a negative control, whereas B cells pulsed with the cognate OVA peptide (pOVA) provided a positive control that bypassed the requirement for intact-protein uptake and processing. Each recipient also received OVA-specific OT-II CD4⁺ T cells and polyclonal CD4⁺ T cells, allowing antigen-specific and nonspecific responses to be evaluated within the same animal. CD45.1⁺ B cells and polyclonal T cells, together with CD45.2⁺ OT-II T cells, were transferred into CD45.1⁺CD45.2⁺ recipients. Congenic markers, lineage identification and fluorescent cell labeling enabled the transferred populations to be distinguished from one another and from recipient cells (Fig. 5a and Supplementary Fig. S3). The transferred B cell and T-cell populations were analyzed 3 days after transfer.

**Figure 5.**
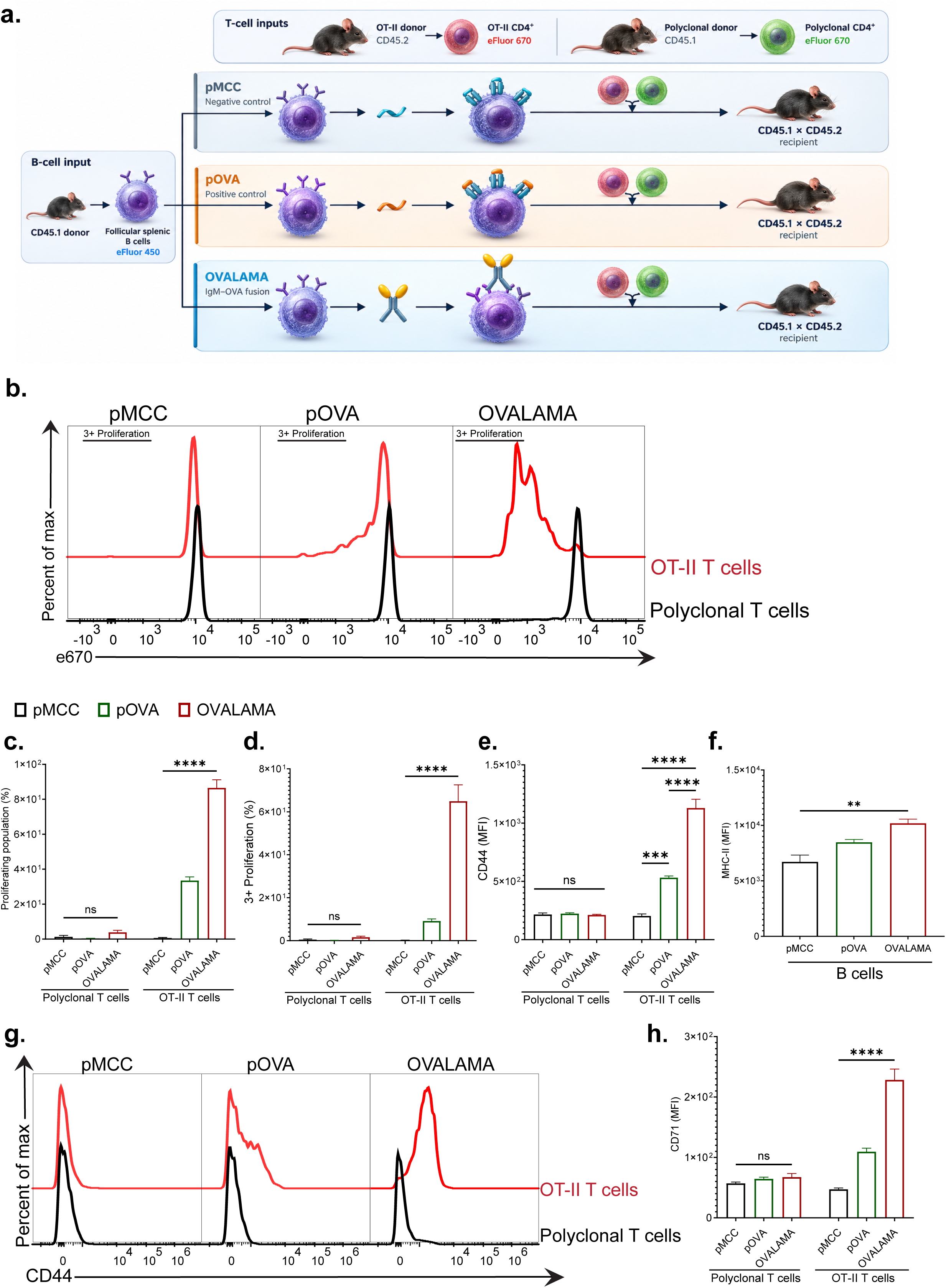
Ex vivo OVALAMA-loaded B cells elicit robust antigen-specific T-cell responses following adoptive transfer. **a)** Experimental design: Follicular splenic B cells isolated from CD45.1⁺ donor mice were labeled with eFluor 450 and incubated with OVALAMA at 37 °C for up to 4 h. B cells pulsed with an irrelevant moth cytochrome c peptide (pMCC) or the cognate OVA peptide (pOVA) served as negative and positive controls, respectively. B cells were washed before adoptive transfer into CD45.1⁺CD45.2⁺ recipients together with CD45.2⁺ naïve OT-II CD4⁺ T cells and CD45.1⁺ naïve polyclonal CD4⁺ T cells, both labeled with eFluor 670. Transferred B cell and T-cell populations were analyzed by flow cytometry 3 days after transfer. The gating strategy used to distinguish transferred populations from recipient cells is shown in Supplementary Fig. S3. **b)** Representative proliferation-dye dilution profiles of transferred OT-II T cells (red) and polyclonal T cells (black) in recipients of pMCC-pulsed, pOVA-pulsed or OVALAMA-loaded B cells. **c,d)** Quantification of the total proliferating population, defined as cells completing at least one division **(c)** and the percentage of transferred T cells completing at least three divisions **(d). e)** Surface expression of CD44 (MFI) of polyclonal and OT-II T cells. **f)** Surface MHC-II expression in adoptively transferred B cells recovered from recipient mice. **g)** Representative CD44 expression histograms. **h)** Surface expression of the transferrin receptor CD71 in transferred OT-II and polyclonal CD4⁺ T cells. Surface-marker expression in **(e,f,h)** is presented as mean fluorescence intensity (MFI). Black, pMCC; green, pOVA; red, OVALAMA in the bar graphs. ns, P > 0.05; **, 0.001 < P ≤ 0.01; ***, 0.0001 < P ≤ 0.001; ****, P ≤ 0.0001.

OVALAMA-loaded B cells elicited pronounced OT-II T-cell proliferation, whereas OT-II cells in recipients of pMCC-pulsed B cells remained largely undivided. Although pOVA-pulsed B cells induced a detectable response, OVALAMA loading produced substantially more extensive proliferation, including a greater proportion of OT-II cells undergoing at least three divisions (Fig. 5b–d). This enhanced proliferative response was accompanied by increased expression of the activation marker CD44 (Fig. 5e,g) and the transferrin receptor CD71 (Fig. 5h), which we previously used as a downstream indicator of mTORC1-dependent metabolic remodeling during CD4⁺ T-cell activation^31^. Thus, under the conditions tested, OVALAMA-loaded B cells elicited stronger antigen-specific T-cell responses than B cells loaded directly with the cognate peptide.

We also examined the phenotype of the transferred B cells recovered from recipient mice. OVALAMA-loaded B cells exhibited significantly higher surface MHC-II expression than pMCC-pulsed B cells, with pOVA-pulsed B cells displaying intermediate levels (Fig. 5f). Thus, the enhanced antigen-specific T-cell response elicited by OVALAMA-loaded B cells was accompanied by increased MHC-II expression in the transferred B cell population.

Importantly, the co-transferred polyclonal T cells remained predominantly undivided and showed little change in CD44 or CD71 expression across the treatment groups (Fig. 5b–e,g,h). These cells experienced the same recipient environment and transferred B cell populations as the responding OT-II cells, providing an internal control against generalized T-cell activation. Together with the lack of an OT-II response to pMCC-pulsed B cells and the response to the cognate pOVA control, these findings establish the antigen specificity of the response elicited by OVALAMA-loaded B cells.

These results extend the utility of OVALAMA beyond continuous-exposure coculture assays to a practical in vivo adoptive-transfer setting. A short ex vivo exposure followed by washing was sufficient to generate B cell preparations that elicited robust antigen-specific T-cell activation and proliferation after transfer. This was achieved using polyclonal B cells in an MHC-compatible congenic system, without introducing an antigen-specific BCR transgene or requiring additional MHC-background crosses. OVALAMA therefore provides a straightforward means of extending studies of BCR-linked antigen acquisition and subsequent T-cell responses from cell culture into intact animals.

## Discussion

OVALAMA provides a standardized route for investigating B cell antigen handling without requiring the endogenous antigen specificity of the B cell population to be known or genetically imposed. Its broader value is therefore not limited to delivering OVA, but lies in making functional antigen-presentation experiments accessible across different B cell populations and experimental models. This could facilitate studies of genetic perturbations, pharmacological interventions and disease-associated B cell states that would otherwise require additional breeding or the reconstruction of an antigen-specific BCR system. The compatibility of the approach with both cell culture and ex vivo loading before adoptive transfer further provides a route for connecting mechanistic observations with their consequences in vivo, where cell migration, survival and interactions with other immune populations contribute to the outcome.

The practical advantages of OVALAMA are particularly evident when considering the breeding requirements of our previous study investigating the effects of TLR9 signaling on B cell antigen presentation^11^. Establishing the B cell-intrinsic contribution of TLR9 to CpG-mediated inhibition of cognate T-cell activation required generating TLR9-deficient MD4 mice expressing the I-A☐ restriction element. Even a streamlined breeding strategy requires three sequential generations to obtain MD4-hemizygous, Tlr9-homozygous knockout mice on an H-2☐/☐ background (Fig. 6). Given the typical generation interval of laboratory mice, obtaining experiment-ready animals through this strategy would require approximately 6-9 months under favorable breeding conditions^32, 33^. Assuming Mendelian inheritance, an equal sex ratio and six weaned offspring per litter, we estimate that approximately 48 offspring would be generated before obtaining the first litter containing animals of the desired experimental genotype. Most of these animals would not be directly usable in the intended antigen-presentation experiment. The production of surplus animals resulting from genotype and sex selection represents a recognized ethical, logistical and financial challenge in research involving genetically modified mice^34, 35^. In contrast, the same biological question could be addressed immediately using OVALAMA, OT-II T cells and B cells isolated from existing TLR9-deficient mice and their corresponding controls on an H-2ᵇ background, without additional breeding. Beyond shortening experimental lead times and reducing genotyping, animal housing and labor costs, this approach directly contributes to the Reduction principle of the 3Rs by eliminating the production of animals associated with these additional crosses. This advantage is particularly important for pilot studies and preliminary investigations, for which extensive breeding may otherwise be undertaken before the existence of a phenotype has been established.

**Figure 6.**
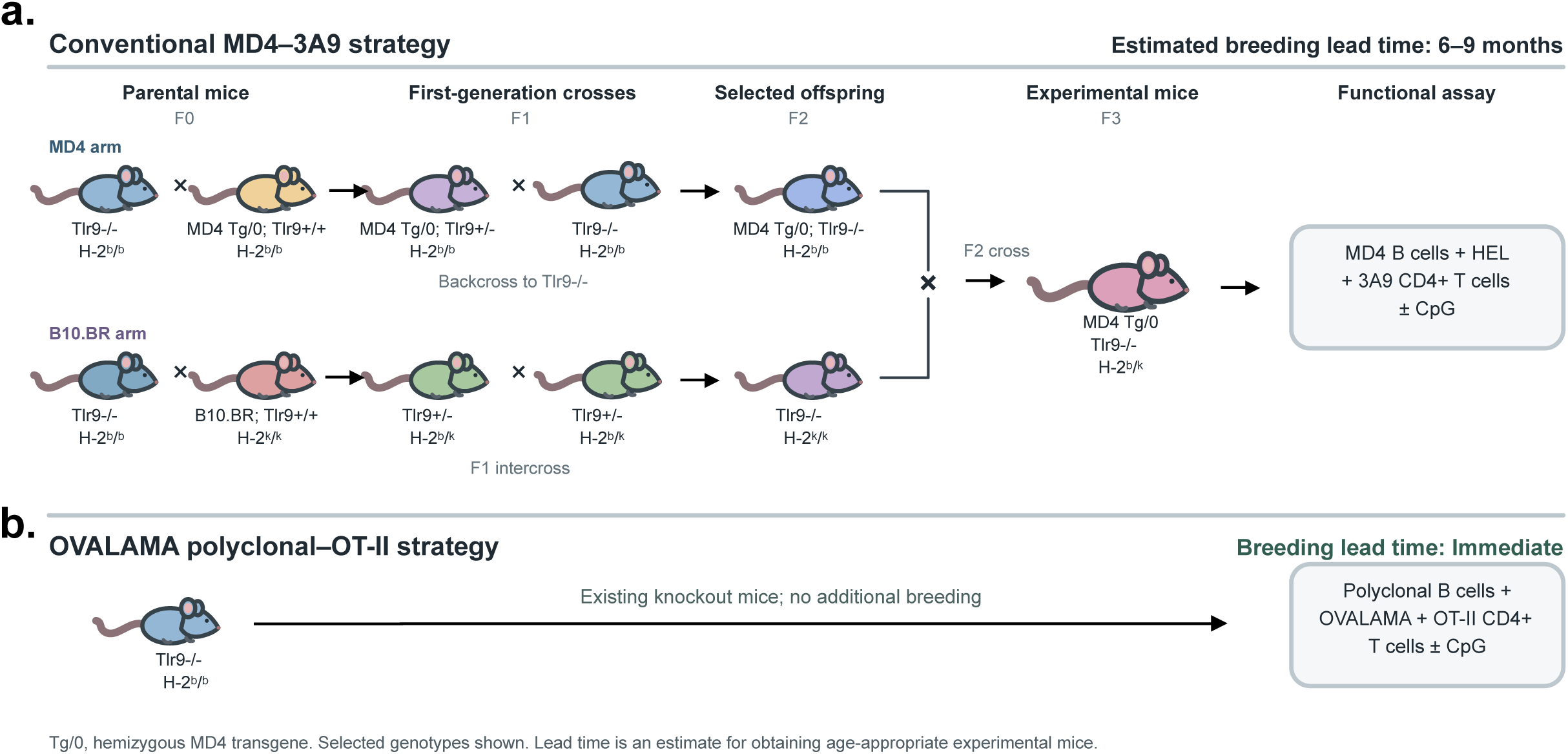
OVALAMA eliminates additional breeding requirements for investigating antigen presentation in existing genetic mouse models. **a)** Schematic representation of a conventional breeding strategy for investigating the effects of TLR9 signaling on B cell antigen presentation using the HEL-specific MD4–3A9 system, as employed in our previous study^11^. In the MD4 breeding arm, Tlr9⁻/⁻ mice on an H-2☐/☐ background are crossed with MD4-transgenic mice, followed by backcrossing of selected MD4-hemizygous offspring to Tlr9⁻/⁻ mice to generate MD4-hemizygous, Tlr9⁻/⁻ animals. In parallel, Tlr9⁻/⁻ mice are crossed with B10.BR mice, and the resulting Tlr9⁺/⁻ H-2☐/☐ offspring are intercrossed to generate Tlr9⁻/⁻ H-2☐/☐ animals. Selected second-generation animals from the two breeding arms are subsequently crossed to generate MD4-hemizygous, Tlr9⁻/⁻ H-2☐/☐ mice suitable for HEL-dependent antigen-presentation assays using 3A9 CD4⁺ T cells in the presence or absence of CpG. **b)** Alternative OVALAMA-based strategy. The same biological question can be investigated directly using polyclonal B cells isolated from existing Tlr9⁻/⁻ mice on an H-2☐/☐ background, OVALAMA and OT-II CD4⁺ T cells in the presence or absence of CpG. No additional breeding is required, eliminating the associated production of surplus offspring and permitting immediate initiation of the experiment when the relevant donor mice and reagents are available. Tg/0, hemizygous MD4 transgene. Only selected genotypes are illustrated. Lead times and offspring numbers are theoretical estimates for the illustrated breeding strategy rather than retrospective measurements of animal use. The comparison refers to breeding requirements and excludes the duration of the functional assay.

An additional practical advantage of OVALAMA is the flexibility in reagent preparation according to the experimental objective. Although the use of purified and quantitatively standardized OVALAMA is preferable for reproducibility and comparisons across experiments, in our experience, simply filtered / concentrated culture supernatants from OVALAMA-producing CHO cells can elicit comparable functional responses in many preliminary assays. This provides a convenient and economical alternative for pilot experiments, particularly when the objective is to establish the presence or absence of an antigen-presentation phenotype before undertaking more extensive investigations. Such an approach further reduces the time and resource requirements associated with preliminary screening, although appropriate control supernatants and subsequent validation using purified OVALAMA remain desirable for quantitative comparisons.

The targeting antibody is an important determinant of the platform’s behavior and should not be considered a fixed component. Although Bet-2 supported the applications examined here, other clones may provide more favorable combinations of binding, receptor engagement, internalization and recombinant expression. Its relatively modest stimulatory activity compared with polyclonal anti-IgM is a potential limitation for applications requiring strong activation. However, a less intense stimulus may also preserve sensitivity to biological effects that would be obscured under saturating stimulation. Polyclonal anti-IgM preparations recognize multiple epitopes and can impose extensive receptor crosslinking that may exceed the extent of receptor engagement encountered under physiological conditions. A more narrowly defined monoclonal stimulus could therefore be advantageous for investigating B cell responses under conditions of submaximal BCR stimulation. Light-chain-specific targeting offers another potential extension. Replacing Bet-2 with an appropriate anti-κ or anti-λ clone could enable antigen delivery to class-switched B cells, including IgG-expressing populations, without depending on the heavy-chain isotype. The use of anti-light-chain reagents to study antigen recognition in human B cell subsets provides a precedent for this strategy, although each version would remain restricted to cells expressing the corresponding light chain^36^.

Additional detection and attachment modules could broaden the experimental uses of the construct. A BirA-recognition biotin-acceptor sequence, such as AviTag, could enable site-specific enzymatic biotinylation, whereas HA or FLAG epitopes could provide alternative detection or capture handles. Related biotinylation and epitope-tagging strategies were used in our previous studies of CD200/CD200R-family proteins and associated constructs, providing practical precedents for this modular approach ^37–39^. Tag placement and linker design would nevertheless need to preserve protein assembly, receptor binding and cargo delivery. Incorporating a pH-sensitive fluorophore or reporter could also extend the platform from endpoint localization to dynamic measurements of antigen delivery into progressively acidified intracellular compartments, as illustrated by pH-sensitive tracking of anti-immunoglobulin ligands in B cells ^36^. Pairing such a reporter with a pH-insensitive reference would help distinguish changes in cargo abundance from changes in its local environment. These measurements would complement assays of antigen processing and functional presentation, enabling different stages of antigen handling to be examined using derivatives of the same molecular platform.

The OVA cargo also creates an opportunity to investigate cross-presentation. Previous work has demonstrated that BCR-targeted OVA-containing antigens can support presentation through both MHC class II and MHC class I under appropriate conditions ^17^. An OVALAMA-based extension could combine direct detection of SIINFEKL–H-2K☐ complexes using the 25-D1.16 antibody with functional responses of OT-I CD8⁺ T cells ^40, 41^. These complementary readouts could help distinguish production of the peptide–MHC complex from the ability to stimulate responding T cells. However, the class II presentation demonstrated here does not establish that the current construct efficiently accesses cross-presentation pathways. Application to this setting may require optimization of antigen exposure, B cell activation state or cargo architecture, together with controls distinguishing processing of the protein from direct peptide loading and presentation by other antigen-presenting cell populations.

Cargo replacement could extend the platform beyond OVA to other antigen-specific T-cell systems. Myelin oligodendrocyte glycoprotein (MOG) is a particularly relevant candidate because the MOG₃₅–₅₅–I-A☐–2D2 system permits investigation of autoreactive CD4⁺ T-cell responses on an H-2ᵇ background ^3, 42^. In preliminary expression experiments, we generated an alternative construct incorporating the extracellular domain of MOG in place of OVA. However, expression of the MOG-containing fusion protein was substantially lower than that of OVALAMA, and this variant was not pursued further. Despite being considerably smaller than OVA, the extracellular domain of MOG adopts a structurally constrained immunoglobulin-like fold and presents challenges in recombinant protein production, including poor solubility ^43, 44^. Cargo-dependent folding, aggregation or incompatibility with the fusion architecture may therefore have contributed to the lower expression of this construct. Alternative designs incorporating smaller protein fragments encompassing the relevant T-cell epitope, rather than the entire extracellular domain, could improve recombinant protein production while retaining the requirement for intracellular antigen processing. Such an approach would preserve the principal experimental advantage of delivering a protein cargo rather than a preformed antigenic peptide. Another attractive candidate is the lymphocytic choriomeningitis virus (LCMV) glycoprotein, or a suitable protein fragment encompassing its GP₆₁–₈₀ epitope, which could be used in conjunction with I-A☐-restricted SMARTA CD4⁺ T cells ^45^. The availability of multiple antigen-specific TCR-transgenic systems compatible with the H-2ᵇ background provides considerable scope for expanding the platform to questions involving both foreign and self-antigens.

An important limitation of OVALAMA in its current form is that it delivers antigen in solution. Like the other soluble antigen-delivery systems summarized in Table 1, OVALAMA does not permit assessment of BCR–antigen affinity from antigen-presentation readouts. Furthermore, soluble antigen delivery does not reproduce the mechanical constraints imposed on B cells during the recognition and extraction of membrane-associated antigens. The mechanical forces exerted by B cells during antigen acquisition from such surfaces constitute an important mechanism of affinity discrimination ^46, 47^. Incorporating OVALAMA into a membrane-associated format could therefore substantially expand its experimental utility by allowing investigation of the mechanical aspects of BCR engagement and antigen acquisition in conjunction with downstream antigen processing and presentation.

Membrane-associated derivatives of OVALAMA could address the limitations imposed by soluble antigen delivery. For example, site-specifically biotinylated OVALAMA could be displayed on membranes containing biotinylated lipids through streptavidin linkers. A further extension would incorporate calibrated oligonucleotide-based tension sensors between the BCR-binding construct and its membrane anchor, allowing mechanical engagement to be related to cargo acquisition and subsequent presentation. Studies by Tolar and colleagues, and by Kwak and colleagues, provide direct precedents for DNA-based force measurements at B cell immune synapses, including sensors carrying anti-immunoglobulin ligands ^36, 48, 49^. Combining these approaches with a protein-bearing surrogate antigen could enable investigations linking the mechanical aspects of BCR engagement and antigen extraction to downstream processing and presentation. Such adaptations would introduce additional engineering challenges, particularly with respect to ligand density, membrane mobility, attachment geometry, valency and tether strength. Nevertheless, they represent attractive directions for expanding the platform beyond soluble antigen acquisition to the study of mechanically regulated B cell responses.

Across these proposed applications, a standardized reagent should not be assumed to produce identical antigen loading in B cells that differ in receptor abundance, activation state or viability. Appropriate calibration and complementary uptake, peptide-loading and presentation controls will remain important when adapting the system to new biological settings. Nevertheless, these requirements do not diminish the broader proof of concept established in this study. Beyond demonstrating the functionality of OVALAMA itself, we provide the molecular blueprint and experimental framework for developing a broader family of recombinant BCR-targeted cargo-delivery systems. By sharing the construct sequences and outlining the workflow from antibody clone selection and hybridoma-derived sequencing through recombinant engineering, protein production, purification and functional validation, we provide a foundation upon which investigators can develop reagents tailored to their own experimental objectives. Targeting clones, antibody scaffolds, antigen cargos, linkers and detection or attachment modules can be modified independently according to the biological question being investigated. Thus, the significance of OVALAMA extends beyond its immediate application to antigen processing and presentation, establishing a versatile design strategy for future investigations of BCR-mediated signaling, antigen acquisition, intracellular trafficking and targeted molecular delivery.

## Materials and methods

### Mice

CD45.2 C57BL/6J (H-2ᵇ; stock no. 000664), CD45.1⁺ C57BL/6 (H-2ᵇ; stock no: 002014), OT-II (H-2ᵇ; stock no:004194) and B10.BR (H-2☐; stock no. 000465) mice were obtained from The Jackson Laboratory. F1 mice expressing both H-2ᵇ and H-2☐ haplotypes were generated by crossing these strains. OVA-specific OT-II TCR-transgenic mice on an H-2ᵇ background were used as a source of antigen-specific CD4⁺ T cells. For adoptive-transfer experiments, CD45.1⁺ C57BL/6 congenic mice provided follicular B cells and polyclonal naïve CD4⁺ T cells, CD45.2⁺ OT-II mice provided OVA-specific naïve CD4⁺ T cells, and CD45.1⁺CD45.2⁺ F1 mice served as recipients. Age and sex matched animals were used in experiments. Mice were 7-12 weeks old. All mice were bred and maintained at NIAID and The Ohio State University (OSU) animal facilities according to Animal Care and Use Committee (ACUC) standards. Experiments involving mice were approved by NIH and OSU ACUC.

### Isolation of follicular B cells and naïve CD4⁺ T cells

Single-cell suspensions were prepared from mouse spleens, and erythrocytes were removed by ACK lysis. Splenic follicular B cells were enriched using immunomagnetic negative selection based on our previously described protocols^50^. To enrich mature follicular B cells, biotinylated anti-CD9 (MZ3) and anti-CD93 (AA4.1) were included in the B cell depletion cocktail to remove marginal-zone and transitional B cells, respectively. The desired population was CD19⁺B220⁺CD9⁻CD93⁻.

Naïve CD4⁺ T cells were isolated from OT-II or polyclonal donor spleens using the negative-selection and/or flow-cytometric sorting approaches established in our laboratory^51, 52^. For sorting of naïve T cells, the recorded panel comprised CD4, CD44 and CD62L, permitting enrichment of CD4⁺CD44☐☐CD62L☐⍰ cells.

### Cell culture and stimulation reagents

Primary lymphocytes were maintained in complete RPMI 1640 medium (RF10) containing 10% fetal bovine serum, 10 mM HEPES (pH 7.3), 2 mM L-glutamine, 0.1 mM non-essential amino acids, 1 mM sodium pyruvate, 50 µM β-mercaptoethanol, 50 U/mL penicillin and 50 µg/mL streptomycin, at 37 °C in a humidified atmosphere containing 5% CO₂, following our established culture conditions. Polyclonal anti-mouse IgM F(ab′)₂ (Jackson Immunoresearch) and CpG (ODN1826; invivogen) oligodeoxynucleotide were used as BCR and TLR9 stimuli, respectively.

### Selection and sequencing of an anti-mouse IgM monoclonal antibody

Two rat monoclonal antibodies against mouse IgM, clone 331.12 (ATCC TIB-129; rat IgG2b)^27^ and clone Bet-2 (ATCC HB-88; rat IgG1)^28^ were evaluated for their capacity to stimulate primary B cells. Purified follicular splenic B cells were seeded in 96-well plates at 2.5 × 10☐ cells per well in complete RPMI supplemented with a final concentration of 5 µg/mL of each monoclonal antibody or polyclonal anti-IgM in a final volume of 200 µL. Control wells received medium alone. After 24 h, cells were stained for CD19, CD69, CD86 (Biolegend) and viability using a fixable near-infrared dye (Thermofisher), fixed with 4% paraformaldehyde (PFA), and analyzed by flow cytometry. CD69 and CD86 fluorescence intensities were determined in viable B cells. The Bet-2 hybridoma (ATCC HB-88) was subsequently obtained and expanded, and viable hybridoma stocks were submitted to GenScript for antibody variable-region sequencing.

### Design and construction of the recombinant OVALAMA expression vector

The recovered Bet-2 heavy- and light-chain variable-region sequences were used to design a chimeric antibody with human IgG2σ heavy-chain and human κ light-chain constant regions. The IgG2σ variant was chosen to minimize Fc-mediated effector interactions^29, 30^. The engineered heavy chain (MOH) comprised, from N to C terminus, the Bet-2 heavy-chain variable region with its native secretion signal (137 amino acids), the human IgG2σ constant region (326 amino acids), an 18-amino-acid (GGS)₆ linker, chicken OVA (NCBI accession AAB59956.1; UniProt P01012; 385 amino acids excluding the initiating methionine), and a C-terminal His₈ tag. The light chain (ML) comprised the Bet-2 light-chain variable region with its native secretion signal (125 amino acids) and the human κ constant region (106 amino acids; UniProt P0DOX7). The encoded heavy and light chains contained 874 and 231 amino acids, respectively, including their secretion signal sequences. The heavy and light chains were designed to assemble into a bivalent IgG-based fusion containing two OVA cargos.

The coding sequences were codon-optimized and synthesized by GenScript for insertion into the dual-expression vector pBudCE4.1. The heavy-chain cassette was designed for cloning between HindIII and ScaI (ScaI replaced the initially planned XbaI site), and the light-chain cassette between KpnI and XhoI. The resulting construct was designated pB-MO. Complete nucleotide and deduced amino acid sequences of the OVALAMA heavy and light chains, with the component boundaries and other relevant construct sequence information, are provided in Supplementary Document 1.

### Recombinant protein expression and purification

The pB-MO construct was introduced into Chinese hamster ovary (CHO) cells to establish a stable OVALAMA-producing cell line. Culture supernatants were harvested for downstream analysis and purification. For preliminary experiments, clarified/filtered (100k molecular weight cut off filter and PBS washed) OVALAMA-containing CHO-cell culture supernatants were also used directly.

OVALAMA was purified by Protein A affinity chromatography using a Protein A column (GE Healthcare). In the documented preparation, 500 mL of harvest medium was applied to a PBS-equilibrated column at 0.4 mL/min. Following loading, the column was washed with PBS and bound protein was eluted with 100 mM glycine-HCl (pH 2.5). Eluate was collected in 1-mL fractions, each containing or immediately mixed with 170 µL of 1 M Tris (pH 8.0) for neutralization. The purified material was used for the biochemical analyses described below.

### SDS-PAGE and immunoblotting

Protein A-purified OVALAMA was subjected to SDS-PAGE under reducing and nonreducing conditions to examine the component chains and assembled fusion protein, respectively. Protein bands were visualized alongside molecular-mass standards. Parallel samples were analyzed by immunoblotting using horseradish peroxidase (HRP)-conjugated antibodies specific for the polyhistidine tag and human κ light chain.

### Confocal microscopy and intracellular localization of OVALAMA

Isolated follicular splenic B cells were incubated at 37 °C in complete medium containing OVALAMA for 10 min or 1 h. The fusion protein remained present throughout the incubation; this was a continuous-exposure experiment rather than a pulse–chase assay. Cells were fixed at the indicated time points and stained for OVALAMA and one of the intracellular markers CD71, LAMP1 or H2-M, together with DAPI. Markers were detected with rat anti-mouse antibodies against CD71 (early endosome; BioLegend #113802), LAMP1 (late endosome; Invitrogen #14-1071-82) or H2-M (antigen-presenting compartment; BD #552405), followed by Alexa Fluor 594 (AF594)-conjugated mouse anti-rat IgG2a (BioLegend #407509; for CD71 and LAMP1) or anti-rat IgG1 (BioLegend #407409; for H2-M). OVALAMA was detected with biotinylated anti-OVA (Rockland #20046335) and Alexa Fluor 488 (AF488)-streptavidin (Invitrogen #S11223). The compartment-marker staining strategy was based on our previously described confocal analysis of BCR-internalized antigen^11^.

Images were acquired using a Nikon Eclipse Ti-E inverted fluorescence microscope equipped with a CSU-W1 spinning-disk confocal unit (Yokogawa Electric Corporation) with 50 µm pinholes, a 100× oil-immersion objective (CFI Plan Apochromat Lambda, NA 1.45; Nikon), and an sCMOS camera (Prime 95B; Teledyne Photometrics). Image acquisition was controlled using NIS-Elements software (Nikon), with an exposure time of 200 ms per channel. Excitation was provided by a multi-line laser unit (MLC400B; Agilent Technologies) at wavelengths of 405, 488, and 561 nm, with nominal laser power settings of 30%, 100%, and 100%, respectively. Fluorescence was collected using a quad-band dichroic beamsplitter (Di01-T405/488/568/647; Semrock) and a BrightLine quad-band emission filter (FF01-446/523/600/677; Semrock)

Fluorescence colocalization analysis was performed using the Coloc module of Imaris software (Oxford Instruments). OVA-IgM-associated fluorescence was assigned to channel A (green), whereas fluorescence corresponding to CD71, H2M, or LAMP-1 was assigned to channel B (red). Fluorescence intensity thresholds were manually established based on images of negative control cells incubated in the absence of OVA-IgM and inspection of fluorescence intensity histograms. The threshold for channel A was maintained at 86.1 arbitrary units across all experimental conditions. Channel B thresholds were set to 86.1 arbitrary units for CD71 and LAMP-1 and 60.6 arbitrary units for H2M and were maintained consistently across both time points for each compartment marker.

Colocalization was quantified directly from fluorescence intensity measurements without object-based compartment segmentation or surface reconstruction. Voxels exhibiting fluorescence intensities above the established thresholds in both channels were classified as colocalized and visualized using a computationally generated colocalization channel displayed in magenta. The percentage of the analyzed region of interest (ROI) volume colocalized was calculated by dividing the number of colocalized voxels by the total number of voxels within the ROI and multiplying by 100.

As an additional measure of colocalization, the percentage of above-threshold compartment-marker fluorescence colocalized with OVALAMA was calculated by dividing the integrated compartment-marker fluorescence within colocalized voxels by the total above-threshold compartment-marker fluorescence within the ROI and multiplying by 100. Measurements were obtained from five individual cells per condition and exported for graphing and statistical analysis in GraphPad Prism.

### B cell–T-cell coculture and soluble OVA controls

Purified naïve OT-II CD4⁺ T cells were labeled with Cell Proliferation Dye eFluor 450 (Thermo Fisher Scientific/eBioscience) before culture, following the laboratory’s previously established proliferation assay^51, 52^. T cells were cultured alone or with an equal number of purified follicular B cells (T:B ratio 1:1; 70,000–110,000 cells of each type per well) in the presence of 0, 0.3, 3 or 30 µg/mL OVALAMA for 72 h. OVALAMA remained in the culture medium for the entire incubation. In additional cultures, polyclonal anti-IgM (5 µg/mL) or CpG (1 µM) was added. Cells were stained with anti-CD4, anti-CD19, anti-CD44 and a fixable near-infrared viability dye. T-cell viability, CD44 expression and division-associated eFluor 450 dilution were measured by flow cytometry. The fraction of viable CD4⁺ T cells that had completed at least three divisions was used as a measure of extensive proliferation.

For the soluble-antigen comparison, follicular B cells and naïve OT-II T cells were cultured with unconjugated OVA (Sigma) at concentrations up to 100 µg/mL. After 48, 72 and 96 h, T-cell proliferation and CD44 expression were determined as above (Supplementary Fig. S1).

### Ex vivo antigen loading and adoptive transfer

A congenic adoptive-transfer approach was used to evaluate the ability of antigen-loaded B cells to elicit antigen-specific T-cell responses in vivo, building on our earlier congenic cell-tracking experiments^10, 52, 53^. Follicular B cells isolated from CD45.1⁺ donors were labeled with eFluor 450. B cells were incubated at 37 °C with OVALAMA for up to 4 h or pulsed with the cognate OVA₃₂₃–₃₃₉ peptide (pOVA) or an irrelevant moth cytochrome c peptide (pMCC) as positive and negative controls, respectively. Peptide pulsing was performed with 10 µM peptides for 1 h at 37 °C. The cells were then washed twice with PBS to remove unbound antigen before transfer.

Naïve CD45.2⁺ OT-II CD4⁺ T cells and naïve CD45.1⁺ polyclonal CD4⁺ T cells were separately purified and labeled with eFluor 670. Each recipient received antigen-loaded CD45.1⁺ B cells together with both T-cell populations. Per recipient, 5 × 10☐ B cells, 1 × 10☐ OT-II T cells and 1 × 10☐ polyclonal CD4⁺ T cells (7 × 10☐ cells in total; OT-II:polyclonal T-cell ratio 1:1; T:B ratio 1:5 for each T-cell population) were injected retro-orbitally in a volume of 150 µL using a 25-gauge needle. CD45.1⁺CD45.2⁺ recipients permitted discrimination of the transferred cells from host cells by congenic-marker and lineage staining.

Three days after transfer, recipient cells were recovered and analyzed by flow cytometry. Donor B cells and polyclonal T cells were identified by CD45.1 single positivity and lineage markers, whereas donor OT-II T cells were identified by CD45.2 single positivity and CD4 expression. Double-positive host cells were excluded from the donor gates. The fraction of donor T cells undergoing at least one division and the fraction undergoing at least three divisions were determined from eFluor 670 dilution. CD44 and CD71 expression was quantified separately in the transferred OT-II and polyclonal CD4⁺ populations. The gating strategy is shown in Supplementary Fig. S3.

### Flow cytometry and data analysis

Flow cytometry data were acquired using a three-laser BD LSR II, a five-laser BD LSRFortessa X-20, or a five-laser BD FACSymphony A3 (BD Biosciences) operated with BD FACSDiva software. Gating and mean fluorescence intensity (MFI) measurements were performed using FlowJo (v10.8). Statistical analyses and graphical representations were generated using GraphPad Prism. Where appropriate, groups were compared using one-way or two-way ANOVA followed by Tukey’s multiple-comparisons test, Mann-Whitney U Test or Welch’s t-test for pairwise comparisons. The statistical tests, measures of variability and significance thresholds are specified in the respective figure legends.

## Author contributions

MA conceived the project. MA and BA supervised the project. SMG, ZZ, JH, AmS, MVP, CKC, AC, VS, AnS, BA, and MA performed the experiments. MA, BA, and SKP secured funding. MA, BA, TN, SMG, and JH analyzed the data. MA, BA, and SMG wrote the manuscript. SKP and PDS reviewed and edited the manuscript.

Author identifiers used in contributions: AmS = Amir Shoja; AnS = Anisha Sharma.

## Acknowledgements

We thank Dr. Comert Kural for providing access to instrumentation, Mirna Pena for technical assistance, and Valeria Arteaga Muniz for methodological assistance.

This work was supported by the Intramural Research Program of the National Institutes of Health, National Institute of Allergy and Infectious Diseases (Susan K. Pierce); startup funds from The Ohio State University College of Medicine (Munir Akkaya and Billur Akkaya); National Institute of Allergy and Infectious Diseases grant DP2AI154451 (Billur Akkaya); National Institute of General Medical Sciences grant R35GM155038 (Munir Akkaya); and an Ohio State University Infectious Diseases Institute Pilot Grant (Munir Akkaya).

---

**Supplementary Figure S1.**
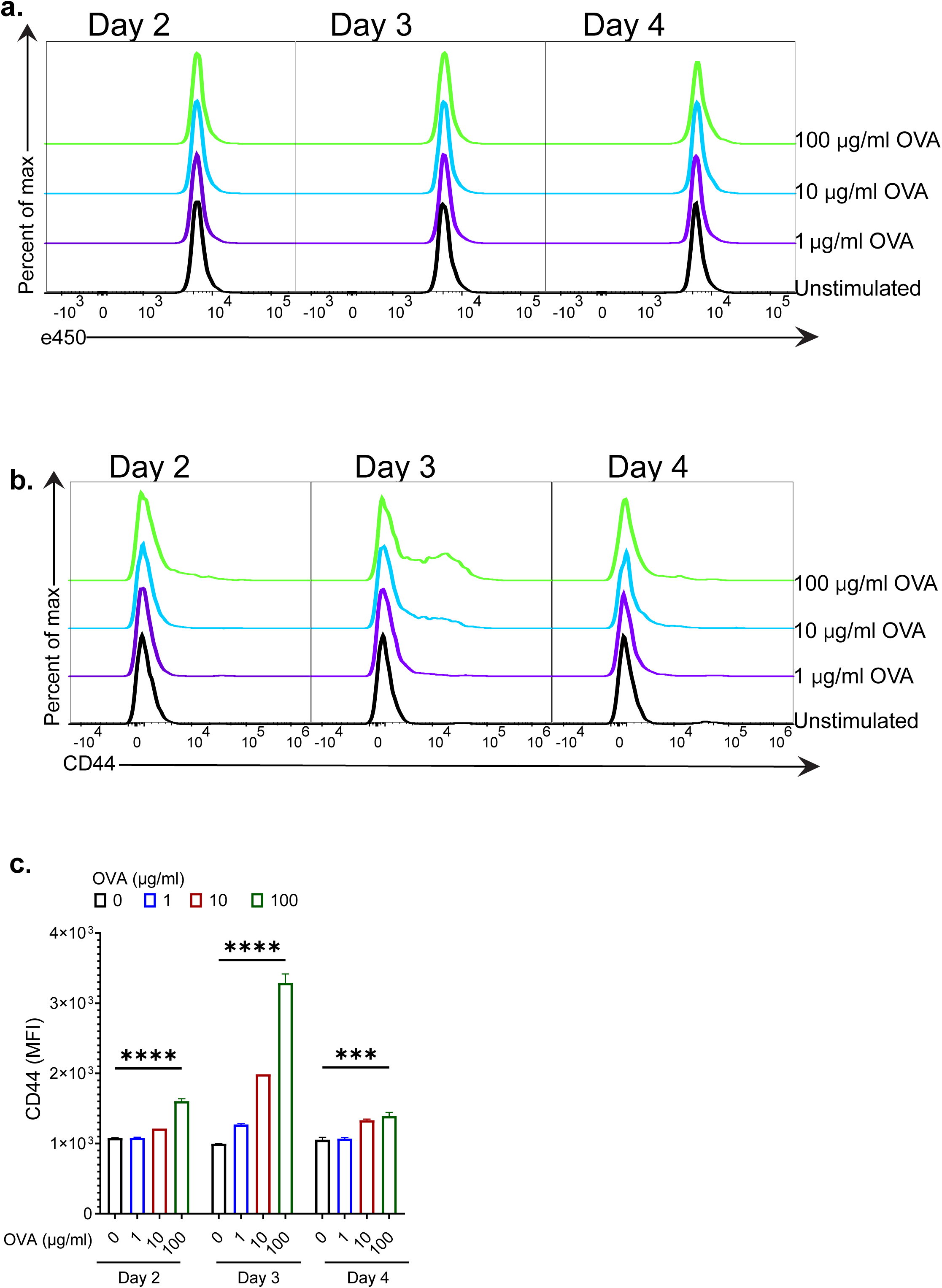
Untargeted soluble OVA does not induce OT-II T-cell proliferation despite increasing CD44 expression. Isolated murine splenic follicular B cells were cocultured with eFluor 450-labeled naïve OT-II CD4⁺ T cells in the presence of 0, 1, 10 or 100 µg/mL soluble OVA. T-cell proliferation and surface CD44 expression were assessed by flow cytometry after 2, 3 and 4 days of culture. **a)** Representative proliferation-dye dilution profiles of OT-II T cells at the indicated OVA concentrations and time points. **b)** Representative histograms of surface CD44 expression in OT-II T cells at the corresponding OVA concentrations and time points. Black, unstimulated; purple, 1 µg/mL OVA; cyan, 10 µg/mL OVA; green, 100 µg/mL OVA. **c)** Quantification of CD44 mean fluorescence intensity (MFI) in OT-II T cells on days 2, 3 and 4. Data are representative of two independent experiments. Bars represent means and error bars represent SD. ***, 0.0001 < P ≤ 0.001; ****, P ≤ 0.0001 (two-way ANOVA with Tukey’s multiple-comparisons test).

**Supplementary Figure S2.**
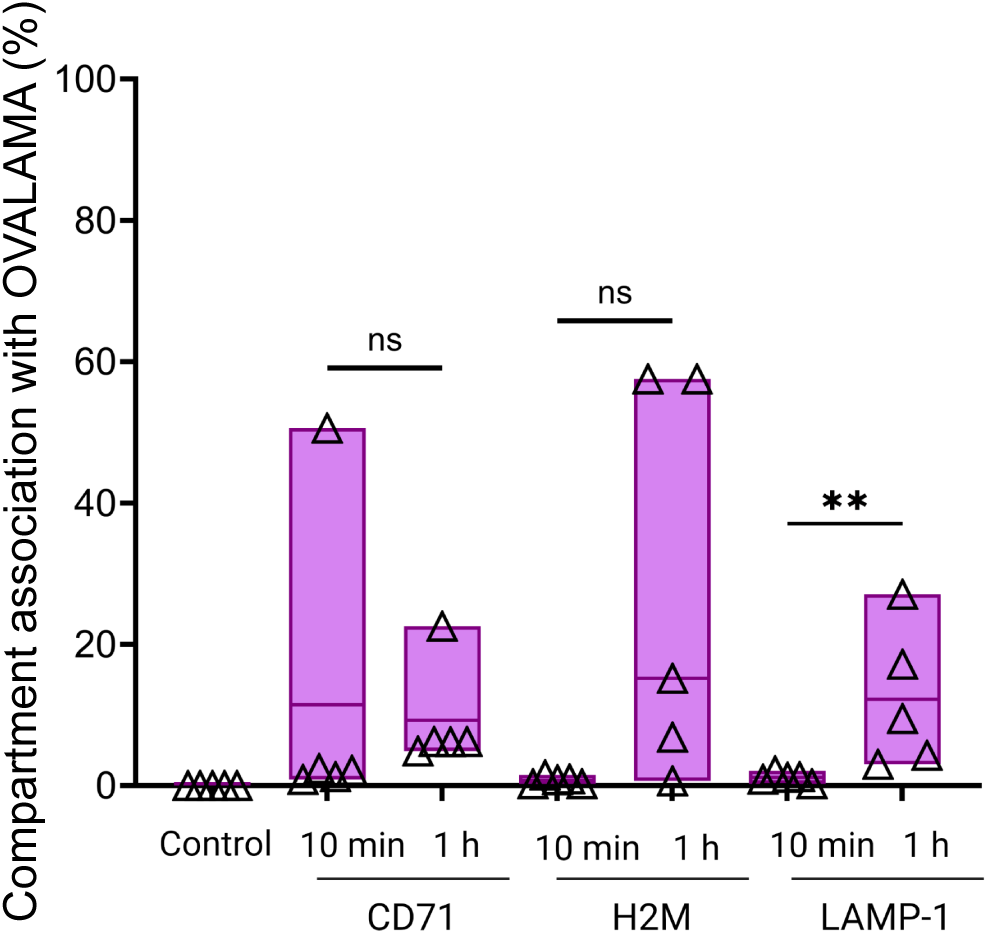
Association of intracellular compartment-marker fluorescence with OVALAMA. B cells incubated with OVALAMA for 10 min or 1 h were analyzed for colocalization with CD71, H2-M or LAMP1. The percentage of above-threshold compartment-marker fluorescence colocalized with OVALAMA is shown. Cells incubated in the absence of OVALAMA and stained with secondary antibody and CD71 served as negative controls. Each symbol represents an individual cell (n = 5 per condition). Floating bars indicate the minimum and maximum values, with horizontal lines representing medians. Statistical comparisons between time points were performed using two-tailed Mann–Whitney U tests. **, P < 0.01; ns, not significant.

**Supplementary Figure S3.**
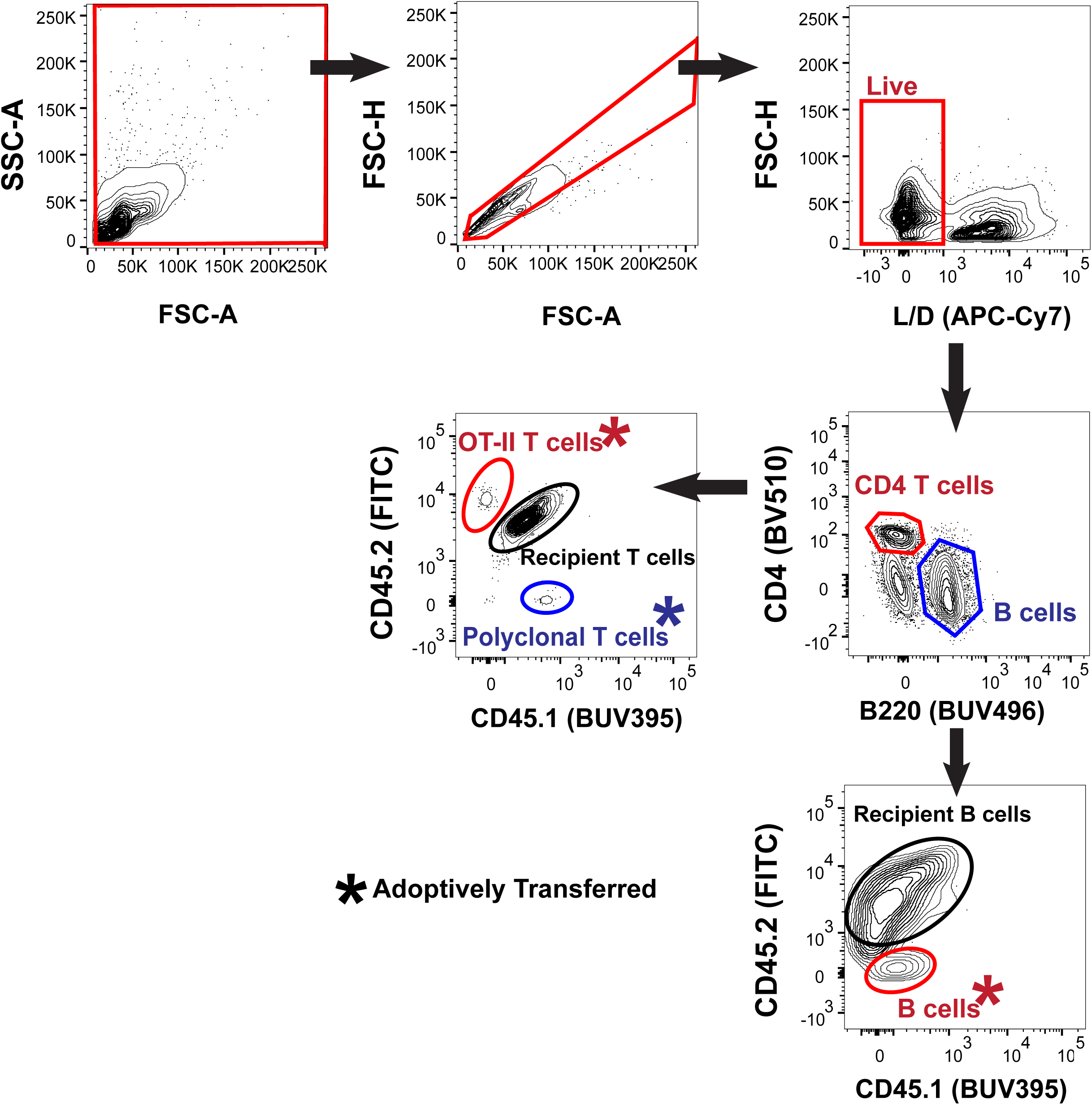
Flow-cytometric gating strategy for identification of adoptively transferred B cell and T-cell populations. Cells recovered from CD45.1⁺CD45.2⁺ recipient mice 3 days after adoptive transfer were initially gated based on forward and side scatter, followed by singlet discrimination using forward-scatter area and height and exclusion of dead cells using a fixable viability dye. CD4⁺ T cells and B220⁺ B cells were subsequently identified within the viable singlet population. Within the CD4⁺ T-cell gate, expression of the congenic markers CD45.1 and CD45.2 was used to distinguish transferred CD45.1⁻CD45.2⁺ OT-II T cells, transferred CD45.1⁺CD45.2⁻ polyclonal T cells and CD45.1⁺CD45.2⁺ recipient T cells. Within the B cell gate, transferred CD45.1⁺CD45.2⁻ B cells were distinguished from CD45.1⁺CD45.2⁺ recipient B cells. Asterisks indicate adoptively transferred populations selected for subsequent analysis. FSC, forward scatter; SSC, side scatter; L/D, live/dead viability staining.

