## Supplementary document 1 for "OVALAMA: A Recombinant Surrogate Antigen for Analysis of BCR-Dependent Processing and Presentation"

Supplementary Document 1
OVALAMA construct design and sequences

OVALAMA comprises an anti-mouse IgM heavy-chain fusion (MOH) and a chimeric light chain (ML), encoded in the pBudCE4.1-derived construct pB-MO. MOH contains the Bet-2 heavy-chain variable region, a human IgG2σ constant region, an 18-amino-acid linker, chicken ovalbumin and a C-terminal His₈ tag. ML contains the Bet-2 light-chain variable region and a human κ constant region. Both encoded chains include their native antibody signal peptides.

### 1 Construct organization

Coordinates are one-based and inclusive. Protein positions begin at the initiating methionine of each complete encoded chain. Coding-sequence coordinates begin at the A of ATG and exclude the upstream GCCACC sequence.

| **Chain** | **Component** | **Protein positions** | **Length  aa** | **Coding DNA positions** |
| --- | --- | --- | --- | --- |
| MOH | Bet-2 signal peptide and VH | 1–137 | 137 | 1–411 |
| MOH | Human IgG2σ constant region | 138–463 | 326 | 412–1389 |
| MOH | (GGS)₆ linker | 464–481 | 18 | 1390–1443 |
| MOH | Ovalbumin without initiator Met | 482–866 | 385 | 1444–2598 |
| MOH | His₈ tag | 867–874 | 8 | 2599–2622 |
| ML | Bet-2 signal peptide and VL | 1–125 | 125 | 1–375 |
| ML | Human κ constant region | 126–231 | 106 | 376–693 |

### 2 Sequence lengths

| **Feature** | **MOH heavy chain** | **ML light chain** |
| --- | --- | --- |
| Complete encoded polypeptide | 874 aa | 231 aa |
| Protein-coding sequence excluding stop | 2622 nt | 693 nt |
| Coding sequence including terminal TGA | 2625 nt | 696 nt |
| Complete nucleotide listing including GCCACC | 2631 nt | 702 nt |
| Start codon and terminal stop codon | ATG / TGA | ATG / TGA |

The nucleotide listings are codon-optimized design sequences. Each contains GCCACC immediately upstream of ATG and one terminal TGA. Translation produces the corresponding full amino acid sequence exactly, without an internal stop codon. Encoded lengths include antibody signal peptides and are not mature secreted-chain lengths.

### 3 Reference accessions and engineered residues

The reference records below identify the component sequences. They are not accessions for the complete engineered MOH or ML chains. ATCC HB-88 identifies the parental Bet-2 hybridoma, which produces a rat IgG1, κ antibody against mouse IgM^1^.

| **Component** | **Reference record** | **Relationship to the construct** |
| --- | --- | --- |
| Bet-2 VH and VL | ATCC HB-88 | Parental hybridoma identifier, not a sequence accession. The encoded VH and VL sequences are given in Section 4. |
| Human IgG2σ constant region | UniProtKB P01859-1 | Secreted human IgG2 reference, 326 aa, with the seven substitutions listed below. |
| Chicken ovalbumin | GenBank AAB59956.1; UniProtKB P01012, SV 2 | Exact match to residues 2–386 of both 386-aa reference proteins. |
| Human κ constant region | UniProtKB P0DOX7, SV 1; UniProtKB P01834, SV 2 | Exact match to P0DOX7 residues 109–214 and P01834 residues 2–107. |

P01859-1 specifies the secreted IgG2 isoform. The IgG2σ sequence differs from that reference only at the seven positions defined by Vafa et al.^2,3^. EU numbering is distinct from both constant-region and complete-MOH numbering.

| **IgG2σ substitution EU numbering** | **Constant-region position** | **Complete MOH position** |
| --- | --- | --- |
| V234A | 114 | 251 |
| G237A | 116 | 253 |
| P238S | 117 | 254 |
| H268A | 147 | 284 |
| V309L | 188 | 325 |
| A330S | 209 | 346 |
| P331S | 210 | 347 |

The ovalbumin cargo begins GSIGA and omits the reference initiator methionine. Its internal, uncleaved signal segment remains present^4,5^. P0DOX7 is a full human κ light-chain record, not a constant-region-only record. The 106-aa segment used here begins TVAAP; it does not include the additional N-terminal Arg present in the 107-aa P01834 reference^6,7^.

#### Ovalbumin epitope coordinates

| **Epitope** | **Amino acid sequence** | **OVA cargo positions** | **Reference OVA positions** | **MOH positions** |
| --- | --- | --- | --- | --- |
| OT-I | SIINFEKL | 257–264 | 258–265 | 738–745 |
| OT-II | ISQAVHAAHAEINEAGR | 323–339 | 324–340 | 804–820 |

Reference OVA coordinates include M1 in AAB59956.1/P01012. Cargo coordinates omit M1 and match the conventional OVA₂₅₇–₂₆₄ and OVA₃₂₃–₃₃₉ nomenclature. The OT-I epitope is listed as a sequence annotation, not as evidence of cross-presentation.

### 4 Complete amino acid sequences

Sequences are written N to C and include the encoded antibody signal peptides. The linker is GGSGGSGGSGGSGGSGGS and the terminal affinity tag is HHHHHHHH. Numbers identify the first residue on each line; spaces and line numbers are not part of the sequence.

#### MOH heavy chain fusion

874 amino acids

```
   1  MDFSISLVFL VLILQSVQCE VQLVESGGGL VQPGSSLKVS CVASRFTFSS YVMHWFRQAP
  61  ENGIEWLAYI NTDSSSAHYA ETVKGRFTIS RDNAKNTVDM QLSSLRSEDT AMYFCARGGI
 121  KVPVDYWGQG VMVTVSSAST KGPSVFPLAP CSRSTSESTA ALGCLVKDYF PEPVTVSWNS
 181  GALTSGVHTF PAVLQSSGLY SLSSVVTVPS SNFGTQTYTC NVDHKPSNTK VDKTVERKCC
 241  VECPPCPAPP AAASSVFLFP PKPKDTLMIS RTPEVTCVVV DVSAEDPEVQ FNWYVDGVEV
 301  HNAKTKPREE QFNSTFRVVS VLTVLHQDWL NGKEYKCKVS NKGLPSSIEK TISKTKGQPR
 361  EPQVYTLPPS REEMTKNQVS LTCLVKGFYP SDISVEWESN GQPENNYKTT PPMLDSDGSF
 421  FLYSKLTVDK SRWQQGNVFS CSVMHEALHN HYTQKSLSLS PGKGGSGGSG GSGGSGGSGG
 481  SGSIGAASME FCFDVFKELK VHHANENIFY CPIAIMSALA MVYLGAKDST RTQINKVVRF
 541  DKLPGFGDSI EAQCGTSVNV HSSLRDILNQ ITKPNDVYSF SLASRLYAEE RYPILPEYLQ
 601  CVKELYRGGL EPINFQTAAD QARELINSWV ESQTNGIIRN VLQPSSVDSQ TAMVLVNAIV
 661  FKGLWEKAFK DEDTQAMPFR VTEQESKPVQ MMYQIGLFRV ASMASEKMKI LELPFASGTM
 721  SMLVLLPDEV SGLEQLESII NFEKLTEWTS SNVMEERKIK VYLPRMKMEE KYNLTSVLMA
 781  MGITDVFSSS ANLSGISSAE SLKISQAVHA AHAEINEAGR EVVGSAEAGV DAASVSEEFR
 841  ADHPFLFCIK HIATNAVLFF GRCVSPHHHH HHHH
```

#### ML light chain

231 amino acids

```
   1  MAPVQLLVLL LLWLPAMRCN IPLTQSPSLL SASVGDRVTL SCKGSQNIVN YLAWYQQKLG
  61  EAPKLLIFNT NSLQTGIPSR FSGSGSGTDY TLTISGLQPE DVATYFCYQY KNGYTFGAGT
 121  KLELKTVAAP SVFIFPPSDE QLKSGTASVV CLLNNFYPRE AKVQWKVDNA LQSGNSQESV
 181  TEQDSKDSTY SLSSTLTLSK ADYEKHKVYA CEVTHQGLSS PVTKSFNRGE C
```

#### Component junctions

The vertical separator marks the component boundary and is not a residue.

| **Junction** | **Flanking amino acid sequence** |
| --- | --- |
| Heavy variable region to constant region | GVMVTVSS \| ASTKGPSV |
| Heavy constant region to linker | SLSLSPGK \| GGSGGSGG |
| Linker to ovalbumin | GSGGSGGS \| GSIGAASM |
| Ovalbumin to His₈ | FFGRCVSP \| HHHHHHHH |
| Light variable region to constant region | AGTKLELK \| TVAAPSVF |

### 5 MOH nucleotide sequence

2631 nt, shown 5′ to 3′. Positions 1–6 are GCCACC; positions 7–2628 encode the 874-aa chain; positions 2629–2631 are TGA. This listing does not contain restriction-site flanks or vector backbone. Numbers identify the first nucleotide on each line.

```
   1  GCCACCATGG ACTTCAGCAT CTCTCTGGTG TTTCTGGTGC TGATCCTGCA GTCCGTGCAG
  61  TGCGAGGTGC AGCTGGTGGA GAGCGGAGGA GGCCTGGTGC AGCCAGGCTC CAGCCTGAAG
 121  GTGTCCTGCG TGGCCAGCAG GTTCACCTTT TCTTCCTACG TGATGCACTG GTTCAGGCAG
 181  GCTCCAGAGA ACGGAATCGA GTGGCTGGCT TACATCAATA CAGATAGCTC TTCCGCTCAT
 241  TATGCCGAGA CAGTGAAGGG CAGGTTCACC ATCAGCCGGG ACAACGCTAA GAATACAGTG
 301  GATATGCAGC TGAGCTCTCT GAGGTCTGAG GACACCGCTA TGTACTTTTG CGCCAGGGGC
 361  GGCATCAAGG TGCCTGTGGA TTATTGGGGC CAGGGCGTGA TGGTGACAGT GTCCAGCGCC
 421  TCCACCAAGG GCCCAAGCGT GTTCCCCCTG GCTCCTTGCT CCCGGAGCAC ATCTGAGTCC
 481  ACCGCCGCTC TGGGCTGTCT GGTGAAGGAC TACTTCCCTG AGCCAGTGAC CGTGTCCTGG
 541  AACAGCGGCG CCCTGACATC CGGAGTGCAC ACCTTTCCTG CTGTGCTGCA GTCTTCCGGC
 601  CTGTACAGCC TGAGCTCTGT GGTGACCGTG CCATCCAGCA ATTTTGGCAC CCAGACATAT
 661  ACCTGCAACG TGGACCATAA GCCCTCTAAT ACAAAGGTGG ATAAGACCGT GGAGAGGAAG
 721  TGCTGCGTGG AGTGCCCACC TTGTCCAGCT CCACCAGCTG CTGCCTCTTC CGTGTTCCTG
 781  TTTCCTCCAA AGCCCAAGGA CACCCTGATG ATCTCCAGGA CACCTGAGGT GACCTGCGTG
 841  GTGGTGGACG TGAGCGCCGA GGATCCCGAG GTGCAGTTCA ACTGGTACGT GGATGGCGTG
 901  GAGGTGCACA ATGCTAAGAC CAAGCCTAGG GAGGAGCAGT TCAACTCCAC ATTTCGGGTG
 961  GTGAGCGTGC TGACCGTGCT GCATCAGGAC TGGCTGAACG GCAAGGAGTA TAAGTGCAAG
1021  GTGTCTAATA AGGGCCTGCC AAGCTCTATC GAGAAGACAA TCTCCAAGAC CAAGGGCCAG
1081  CCAAGAGAGC CCCAGGTGTA CACCCTGCCC CCTTCTCGCG AGGAGATGAC AAAGAACCAG
1141  GTGTCCCTGA CCTGTCTGGT GAAGGGCTTC TATCCTTCTG ACATCTCCGT GGAGTGGGAG
1201  TCCAATGGCC AGCCAGAGAA CAATTACAAG ACCACACCAC CCATGCTGGA CAGCGATGGC
1261  TCTTTCTTTC TGTATAGCAA GCTGACCGTG GATAAGTCTC GCTGGCAGCA GGGCAACGTG
1321  TTTAGCTGTT CTGTGATGCA CGAGGCCCTG CACAATCATT ACACACAGAA GTCCCTGAGC
1381  CTGTCTCCAG GCAAGGGCGG CTCCGGCGGC AGCGGCGGCT CTGGAGGATC CGGAGGAAGC
1441  GGAGGATCCG GAAGCATCGG CGCTGCCAGC ATGGAGTTCT GCTTTGACGT GTTCAAGGAG
1501  CTGAAGGTGC ACCATGCCAA CGAGAATATC TTTTACTGTC CCATCGCTAT CATGTCCGCC
1561  CTGGCCATGG TGTATCTGGG CGCCAAGGAT TCTACAAGGA CCCAGATCAA CAAGGTGGTG
1621  CGGTTCGACA AGCTGCCTGG CTTTGGCGAT AGCATCGAGG CTCAGTGCGG CACATCTGTG
1681  AATGTGCACT CCAGCCTGAG GGACATCCTG AACCAGATCA CCAAGCCAAA TGACGTGTAC
1741  TCTTTCTCCC TGGCTTCCAG ACTGTACGCC GAGGAGAGAT ACCCCATCCT GCCAGAGTAC
1801  CTGCAGTGCG TGAAGGAGCT GTATAGAGGC GGCCTGGAGC CCATCAACTT TCAGACAGCT
1861  GCTGACCAGG CCCGCGAGCT GATCAATTCT TGGGTGGAGT CCCAGACCAA CGGCATCATC
1921  AGGAATGTGC TGCAGCCTTC TTCCGTGGAT TCTCAGACAG CTATGGTGCT GGTGAACGCC
1981  ATCGTGTTCA AGGGCCTGTG GGAGAAGGCT TTTAAGGACG AGGATACACA GGCCATGCCA
2041  TTCCGCGTGA CCGAGCAGGA GTCCAAGCCC GTGCAGATGA TGTATCAGAT CGGCCTGTTC
2101  AGGGTGGCTT CTATGGCCTC CGAGAAGATG AAGATCCTGG AGCTGCCCTT TGCTAGCGGC
2161  ACCATGTCTA TGCTGGTGCT GCTGCCTGAC GAGGTGTCCG GCCTGGAGCA GCTGGAGAGC
2221  ATCATCAACT TCGAGAAGCT GACAGAGTGG ACCAGCTCTA ATGTGATGGA GGAGAGAAAG
2281  ATCAAGGTGT ACCTGCCCCG CATGAAGATG GAGGAGAAGT ATAACCTGAC ATCCGTGCTG
2341  ATGGCCATGG GCATCACCGA CGTGTTCTCC TCCTCCGCCA ATCTGAGCGG CATCTCCAGC
2401  GCCGAGTCCC TGAAGATTAG CCAGGCTGTG CACGCTGCCC ATGCTGAGAT CAACGAGGCT
2461  GGAAGGGAGG TGGTGGGATC CGCCGAGGCC GGCGTGGACG CTGCCAGCGT GTCTGAGGAG
2521  TTTAGAGCTG ATCACCCATT CCTGTTTTGC ATCAAGCATA TCGCTACCAA CGCCGTGCTG
2581  TTCTTTGGCA GGTGCGTGTC CCCACACCAC CATCATCACC ATCACCATTG A
```

### 6 ML nucleotide sequence

702 nt, shown 5′ to 3′. Positions 1–6 are GCCACC; positions 7–699 encode the 231-aa chain; positions 700–702 are TGA. This listing does not contain restriction-site flanks or vector backbone.

```
   1  GCCACCATGG CCCCTGTGCA GCTGCTGGTG CTGCTGCTGC TGTGGCTGCC AGCTATGAGG
  61  TGCAACATCC CACTGACCCA GAGCCCCTCT CTGCTGTCCG CCAGCGTGGG CGACCGGGTG
 121  ACACTGTCTT GTAAGGGCTC CCAGAACATC GTGAATTACC TGGCCTGGTA TCAGCAGAAG
 181  CTGGGCGAGG CTCCCAAGCT GCTGATCTTC AACACCAATT CCCTGCAGAC AGGCATCCCT
 241  AGCAGGTTTT CTGGATCCGG AAGCGGCACC GACTACACCC TGACAATCTC CGGCCTGCAG
 301  CCTGAGGATG TGGCCACATA CTTCTGCTAC CAGTATAAGA ATGGCTATAC CTTTGGCGCT
 361  GGCACAAAGC TGGAGCTGAA GACCGTGGCC GCTCCATCCG TGTTCATCTT TCCCCCTTCC
 421  GACGAGCAGC TGAAGAGCGG CACCGCTTCT GTGGTGTGCC TGCTGAACAA TTTCTACCCC
 481  AGAGAGGCCA AGGTGCAGTG GAAGGTGGAT AACGCTCTGC AGTCTGGCAA TTCCCAGGAG
 541  AGCGTGACCG AGCAGGACTC TAAGGATTCC ACATATAGCC TGTCCAGCAC CCTGACACTG
 601  AGCAAGGCCG ATTACGAGAA GCACAAGGTG TATGCTTGCG AGGTGACCCA TCAGGGCCTG
 661  TCTTCCCCAG TGACAAAGTC TTTTAACCGC GGCGAGTGTT GA
```

### 7 Vector and cloning annotations

The construct-design record names the pBudCE4.1-derived plasmid pB-MO. It specifies HindIII and ScaI for MOH, with ScaI replacing the originally proposed XbaI site, and KpnI and XhoI for ML. The recognition sequences are HindIII, AAGCTT; ScaI, AGTACT; XbaI, TCTAGA; KpnI, GGTACC; and XhoI, CTCGAG. None occurs in the nucleotide listings above. The listed sequences therefore specify the Kozak context and coding regions, not the final vector–insert junctions.

3. UniProtKB. Immunoglobulin heavy constant gamma 2, Homo sapiens. P01859-1, secreted isoform, 326 aa. [Isoform sequence](https://rest.uniprot.org/uniprotkb/P01859-1.fasta)

4. GenBank. Ovalbumin, Gallus gallus. AAB59956.1, 386 aa. [Protein record](https://www.ncbi.nlm.nih.gov/protein/AAB59956.1)

5. UniProtKB. Ovalbumin, Gallus gallus. P01012, sequence version 2, 386 aa. [Reference sequence](https://rest.uniprot.org/uniprotkb/P01012.fasta)

6. UniProtKB. Immunoglobulin kappa light chain, Homo sapiens. P0DOX7, sequence version 1, 214 aa. [Reference sequence](https://rest.uniprot.org/uniprotkb/P0DOX7.fasta)

7. UniProtKB. Immunoglobulin kappa constant, Homo sapiens. P01834, sequence version 2, 107 aa. [Reference sequence](https://rest.uniprot.org/uniprotkb/P01834.fasta)

Database sequences checked 28 November 2026.
